# Quantifying plant generalization on flower-visiting interactions and its environmental drivers using citizen science data

**DOI:** 10.64898/2026.12.10.769636

**Authors:** Jean Cohen, Colin Fontaine, Pierre Barbillon

## Abstract

Flower visiting interactions between plants and insects are essential to pollination. These interactions vary spatially and temporally depending on the environmental context as multiple factors can affect the composition of flower visitor and plant communities. One way to characterize these interactions is through plant generalization, measured as the richness of flower visitors in a fixed period of time. Our objective is to develop a macroscopic understanding of the factors influencing variations in plant generalization of the common flora throughout mainland France. First by quantifying the relative importance of some selected environmental drivers based on their capacity to predict the flower-visitor richness on a given plant and second by comparing generalization among plant genera. We used citizen-science data from a program monitoring plant-pollinator interactions using standardized protocol. Each observation provides the number of different flower visitors observed on a plant species during 20 minutes at a given place and time. We identified several environmental drivers, characterized by groups of variables, that are likely to affect the richness of flower visitors: season, bioclimate, landscape composition, weather anomalies and sampling conditions. Besides, we also accounted for an observer-dependent variability in the sampling process by considering the identity and experience of the participant, the photographic equipment they used and their commitment to the program. For each one of the 20 most sampled plant genera, we used Shapley and Owen values to establish an importance score per group of variables, informing their ability to predict interaction richness while taking into account the covariations between the environmental drivers. Then, we analyzed the marginal effect of plant identity in order to compare generalization among plant genera. Results were processed with and without the group of variables related to observer effects to assess the importance of controlling for the observation process. The relative importance of the different groups of variables showed a common pattern between specialist and generalist plant genera: variations of generalization are best explained by the composition of the surrounding landscape and seasonality. Bioclimate, weather anomalies and sampling conditions were found to be predictors of lower order. Observer effects were key to model predictions although, in our case, controlling for them did not change the calculated importance of the environmental drivers. Finally, we pointed out that limitations may arise when observers’ behaviors are not randomly distributed along the variables of interest.

## Introduction

### Insect decline and the erosion of plant–pollinator interactions

Over the last two decades, evidence from long-term datasets and cross-taxon syntheses has accumulated on widespread declines in insect populations as part of the broader biodiversity crisis (Dirzo et al., 2014). These declines take multiple forms: decreases in abundance (Fox et al., 2023), occupancy (Powney et al., 2019) or biomass (Hallmann et al., 2017), and increases in the number of threatened species (European Commission. Directorate-General for Environment et al., 2026), or extinct species (Ollerton et al., 2014) and their principal proposed drivers include habitat loss, pollution, pathogens, invasive species and climate change (Dicks et al., 2021; Lister and Garcia, 2018; Soroye et al., 2020). Because these drivers act jointly through human activities such as agriculture, industry and urbanisation, disentangling their specific effects remains difficult (Halsch et al., 2025).

In temperate ecosystems, insects are the dominant animal pollinators (Ollerton, 2017) and contribute to the reproduction of an estimated 78% of flowering plant species (Ollerton et al., 2011). Flowering plants are themselves declining (Eichenberg et al., 2021; Walker et al., 2025), with entomophilous species being declining the most (Abrahamczyk et al., 2022), suggesting that pollination is a mechanism directly at stake in this joint decline (Biesmeijer et al., 2006). Beyond changes in abundance and species richness, plant–pollinator communities are reshaped by shifts in spatial distributions and seasonal phenologies leading to spatial or temporal mismatches (Hegland et al., 2009; Kudo and Ida, 2013) and rewiring (Hervías-Parejo et al., 2023). Environmental context also modulates the very ability of plants and pollinators to interact, through mechanisms such as light pollution (Knop et al., 2017) or habitat structure (Cranmer et al., 2012). Understanding how context effects propagate through the diversity of realized interactions is therefore central to anticipating the consequences of environmental change on pollination.

### Plant generalization: environmental drivers and plant-specific response

Plant generalization refers to the inclination of a plant to interact with a diverse set of flower-visiting species, in contrast to specialization on a narrow set of visitors (Waser et al., 1996). Generalization is the prevailing strategy in mutualistic plant–pollinator networks and plays a structural role: it underlies the nested architecture of these networks (Bascompte et al., 2003) and contributes to their stability (Memmott et al., 2004). Because generalization emerges from many pairwise interactions, it integrates properties of the plant, the composition and activity of the surrounding flower-visitor community, and the environmental conditions that shape both.

Environmental drivers operate through the local community context, defining the pool of potential visitors that can effectively reach and interact with the flower (Ollerton et al., 2007), and through direct effects of environmental conditions on visitor activity. Four drivers are particularly relevant at a large scale. First, the season that shapes generalization through the phenologies of plant and visitor communities (CaraDonna et al., 2014; Duchenne et al., 2019). Second, landscape composition and land-use intensity influence pollinator diversity (Winfree et al., 2009) and plant–pollinator network structure, with specialist species typically more vulnerable than generalist ones under land-use intensification (Weiner et al., 2014). Forests and woodlands can provide nesting resources, grasslands offer diverse floral resources, while arable and urban land tend to be less favourable due to disturbance, pesticide use and pollution (Porcher and Fontaine, 2019). Because pollinators have home ranges of various sizes, landscape composition is expected to shape communities at different scales (Bergholz et al., 2022). Third, the climate that structures pollinator distributions and community composition across large-scale climate gradients (Ganuza et al., 2022). Fourth, the weather anomalies that are short-lived events but whose effects on insects can be lagged and cross-generational. Unseasonal temperature or precipitation experienced during the observed cohort’s own development, or by the parent generation, can shape adult biomass variability (Duchenne and Fontaine, 2024; Müller et al., 2024), and can drive phenological mismatches between plants and pollinators (Kudo and Cooper, 2019).

Within a given environmental context, plants differ from one another in terms of generalization depending on their match with the local community of active visitors (Eklöf et al., 2013). The realized interactions are determined by plant traits that describe attractiveness and accessibility of floral resources: floral shape, color and scent all influence the range of visitors a plant can recruit. For instance, open flowers are typically associated with broader visitor spectra (Fenster et al., 2004; Ollerton et al., 2009). Although these traits vary between individuals, their consistency tends to increase with taxonomic proximity: some phylogenetic signal can be found in floral morphology (Rose and Sytsma, 2021) and scent (Knudsen et al., 2006), and closely related plants share flower visitors more often than expected by chance, an effect stronger among congeners (Cirtwill et al., 2020). Plant genus identity may therefore provide a meaningful proxy for plant traits and associated generalization potential.

### Citizen science: opportunity and observer heterogeneity

Capturing spatial and temporal variation in plant generalization across a country requires a sampling effort that traditional field methods may not be able to scale up. Citizen-science programs offer an alternative by mobilising large numbers of volunteers over broad geographical extents, and have become a major source of ecological data (e.g. GBIF, iNaturalist, Pl@ntNet). This scale, however, comes at a cost: opportunistic site choice, presence-only reporting, and heterogeneity across observers introduce sampling biases that must be modelled rather than ignored (Fajgenblat et al., 2025; Williams and Brown, 2019).

The Spipoll program (*Suivi Photographique des Insectes Pollinisateurs*), launched in 2010 by the French National Museum of Natural History (MNHN) and the Office for the Protection of Insects and their Environment (OPIE), addresses part of this trade-off through a semi-standardized protocol: participants freely select a flowering plant species but must then photograph every visitor that looks different from the others during a fixed 20 minute session, this within a 5 meters diameter patch. This allows accessing absences and is a good proxy for the local and instantaneous species richness of visitors (Desaegher et al., 2023). Since 2010, more than 5 000 volunteers have contributed with more than 900 000 photographs of interactions between a plant and a flower-visitor across mainland France.

Even within this protocol, the sampling process depends heavily on the participant. Detecting every visitor, obtaining identifiable photographs of even the smallest or fastest insects, discriminating between morphologically close taxa are all skill and equipment dependent. Multiple sources of observer-dependent heterogeneity are especially relevant. First, participant experience affects both photographic and identification skills: beginners consistently report fewer taxa, and identification quality improves markedly during the first hundred sessions (Anakok et al., 2025; Deguines et al., 2018). Second, photographic equipment (reflex camera vs. smartphone) may set an upper bound on which taxa can be photographed identifiably. Finally, observers demonstrate intrinsic abilities related to their skills and ways of following the protocol that do not vary from one participation to the next. Part of these differences between participants can be captured by their commitment to the program. Together, these effects provide a potential basis for modelling observer effects with a limited number of variables.

### Aims of the study

In this study, we use the Spipoll dataset to quantify plant generalization and its environmental drivers for the 20 most sampled plant genera in mainland France, while controlling for the observation process. Our analysis addresses three questions.

First, which environmental drivers best explain variations in flower-visiting generalization across mainland France? We compare the contribution of season, bioclimate, landscape composition, weather anomalies and sampling conditions. The proposed method is a macroscopic approach which considers the covariations between drivers. Each driver is described by a group of explanatory variables which are analysed together. We use Shapley values (Shapley, 1951) to make a fair partitioning of the explained variations of plant generalization between groups. We also use Owen values (Owen, 1977) between subgroups to provide a more detailed picture of the drivers’ influence.

Second, which common plant genera are the most generalist? We isolate the marginal effect of plant identity from that of the environmental setting and rank genera by their tendency to attract more or less species of flower visitors than expected.

Third, how much does observer heterogeneity contribute to apparent variation in flower-visitor richness, and can it be controlled for? We describe the observer effect as a small set of descriptors and consider it as a group of variables influencing the measure of plant generalization, as any other driver. Results are also reprocessed without the control to assess its impact on the ecological conclusions.

## Material and methods

### The Spipoll monitoring program

#### Field protocol

Spipoll is a French citizen science program that aims to conduct a long-term photographic monitoring of plant-pollinator interactions across the country. An observation session consists in picturing the insects interacting with a chosen plant during 20 minutes. The session starts by choosing, photographing and identifying a mono-specific flower bed to sample. The participant is then asked to enter concise information about the environmental context and the weather conditions. During the sampling period, the observer must shoot every morphospecies (species of flower visitors that appear different from the others) feeding or landing on the flowers of the selected plant species within a 5 meters radius. A smartphone application has been helping with fieldwork since 2020. At home, pictures must be sorted, cropped and entered on the website. As Spipoll does not aim to measure abundance, each morphospecies is entered only once. Then, the participant proposes an identification of its pictures with the assistance of an online determination key tailored for the program that includes 630 possible taxa (http://spipoll.identificationkey.fr/mkey-spipoll.html). Spipoll taxonomy is built on the visual separability between insects: some taxa are mono-specific (*Episyrphus balteatus* for instance), others group several species, genera, families or orders (such as *Flies difficult to identify*). The final step is the online crowd validation of insect pictures identifications. In order to be validated an identification must be accepted by three other participants. Besides validation, users of the Spipoll website also have the possibility to suggest reidentifications and to comment on insect pictures. We call a collection the data associated with an observation session. It includes pictures of insect morphospecies and their identifications, pictures of the sampled plant and its identification, and metadata (coordinates of the sampling location and environmental context).

#### Data volume and coverage

To date, more than 800,000 were photographed in nearly 100,000 collections. Since the beginning of the program in 2010, 5,500 volunteers have together observed flowers for more than 32,000 hours. This huge quantity of data is spread across the entire French territory with a higher density in the most populated areas. For our study, we considered collections from 2010 to 2024 on mainland France exclusively.

### Data preparation

#### Response variable: observed richness of flower-visiting interactions

The number of different insect morphospecies in a collection is referred to as the richness of flower-visiting interactions. It is considered as a proxy of the specific richness of flower-visitors, as the 20 minutes sampling makes it unlikely that a morphospecies seen more than once would in fact be two or more different species that cannot be visually separated. As we limit in time the measure of interaction richness, the observation is most likely to be driven by the most frequent interactions: the Spipoll sampling informs not only on the number of possible visitors but also on the distribution of their interactions. Therefore, we consider it a good metric for measuring plant generalization (Sahli and Conner, 2006). Since we are only interested in the richness of the insect population, not their identity, we chose to include non-validated identifications. We filtered the data to ensure that monospecific taxa incorrectly entered multiple times were only counted once.

#### Plant identity and genus selection

Plant pictures were re-identified with the Pl@ntNet API (version 7.4, March 2026) and were aggregated at the genus level in order to increase the reliability of the automatic identification. Collections with an identification score at the genus level lower than 0.7 were discarded. We finally restricted our study to the 20 most sampled plant genera: *Achillea*, *Bellis*, *Centaurea*, *Cirsium*, *Daucus*, *Euphorbia*, *Geranium*, *Hedera*, *Heracleum*, *Lavandula*, *Leucanthemum*, *Mentha*, *Prunus*, *Ranunculus*, *Rosa*, *Rubus*, *Salvia*, *Taraxacum*, *Trifolium* and *Viburnum*, including both wild and ornamental flowers. The selected genera were sampled between 653 and 1,908 times (*Geranium* and *Taraxacum*, respectively) accounting for a total of 21,436 collections. Figure 1 shows the distribution of the selected collections and Figure A1 provides genus level spatial distributions and species compositions.

**Figure 1.**
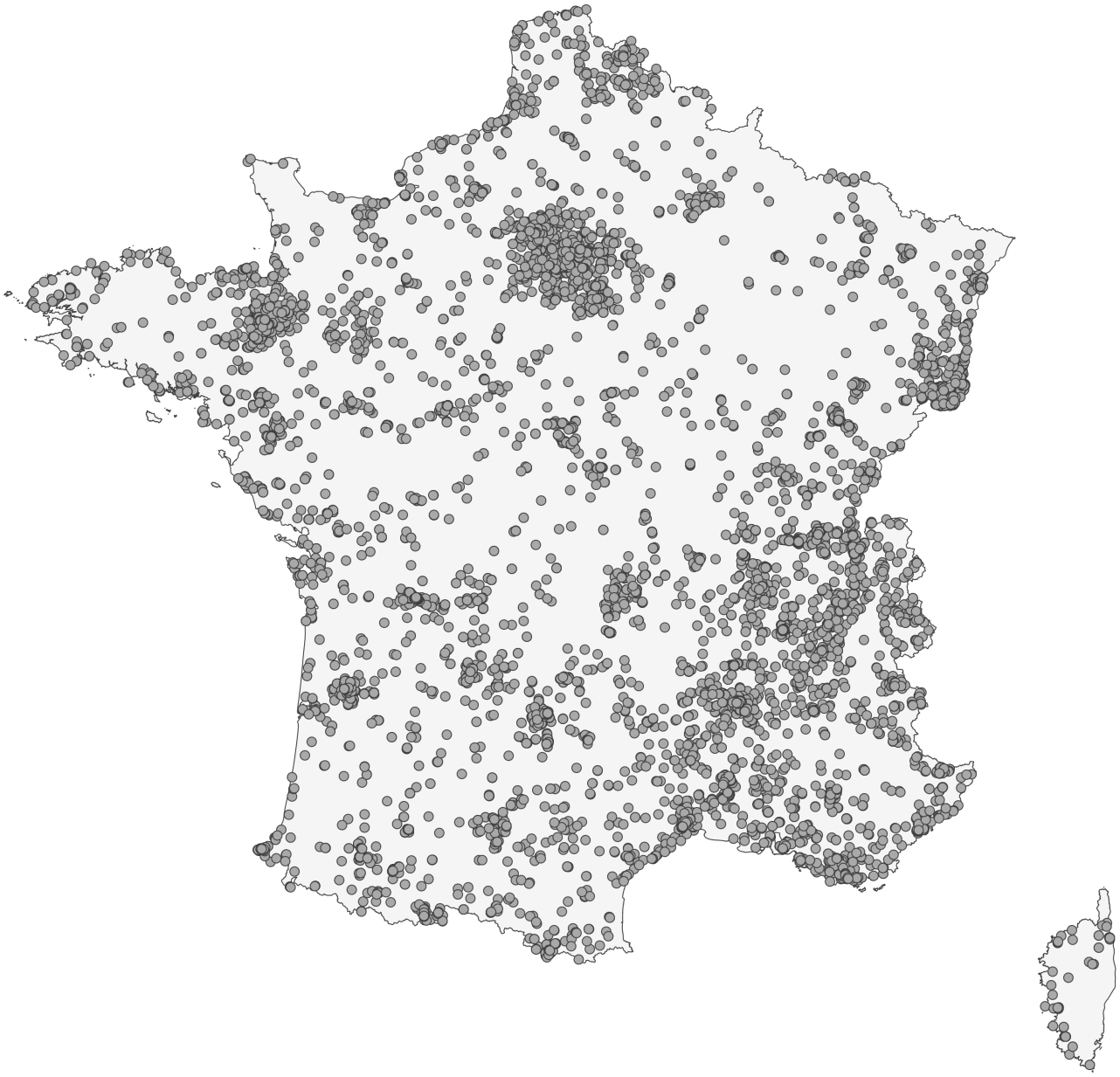
Locations of the 21,436 Spipoll collections made on the 20 most sampled plant genera between 2010 and 2024

### Groups of explanatory variables

#### Season

To account for seasonal effects related to plant and insect phenology, we characterised each collection by its Julian day (number of days elapsed between January 1st of the sampling year and the sampling day), referred to as *day of the year*.

#### Landscape composition

Landscape composition describes insect habitats and plant assemblage. It was extracted from CORINE Land Cover, an European database of land occupations consisting of vector shapes designed from human interpretation of satellite data. Polygons in the dataset are classified in 44 different land use classes at the more detailed resolution level (level 3). More general levels are also available: level 2 containing 15 classes and level 1 containing 5 classes (1: artificial areas, 2: agricultural areas, 3: forests and semi-natural habitats, 4: wetlands and 5: water bodies) (Kosztra et al., 2017). The classes are named according to the hierarchical nomenclature, eg. ’1’ is the first class of the more general level (level 1), ’11’ is the first subclass of the class ’1’ (level 2) and ’111’ is the first subclass of the class ’11’ (level 3). To account for temporal variations, we used the 2006 dataset for participations between 2010 and 2012, the 2012 dataset for 2013-2018 and the 2018 dataset for 2019-2024. Since insects have a wide spectrum of home range sizes (Bergholz et al., 2022; Meyer et al., 2009; Steffan-Dewenter et al., 2002), it is important to consider the effect of landscape composition at various distances from the sampling point. For each Spipoll collection, we evaluated the proportion of areas of each land cover class within circular buffers around the location of sampling. Three buffer radii were chosen: 1, 250 and 1000 meters. For each collection, buffer compositions at levels 1, 2 and 3 were extracted with the R package corine.land.cover.landuse.extraction (v1.0.0) (Cohen and Guerber, 2025).

#### Bioclimate

Bioclimatic variables were taken into account because they influence spatial distributions of insects; they have previously been used for niche modeling (Barbet-Massin et al., 2013; Medley, 2010; Villemant et al., 2011). They were computed using temperature and precipitation data extracted from the E-OBS database, a set of daily meteorological metrics that covers Europe (Cornes et al., 2018). The E-OBS rasters are interpolated from the stations of the E-CA&D dataset. We used the v31.0 version with a 0.1° resolution grid (roughly 10 km) with data ranging from January 1, 1950 to December 31, 2024. For each month, daily precipitation and minimal and maximal temperatures were temporally averaged over the period 1980-2009: a 30-year period anterior to the first participation. For each of the three metrics, 12 raster maps were produced from averaged January to averaged December from which we computed the 19 BIOCLIM variables with the R package dismo (Hijmans et al., 2010).

#### Weather anomalies

We used temperature and precipitation anomalies because we expected them to impact plant generalization directly and indirectly. The direct effect is immediate and affects sampling; insects are less likely to visit flowers under difficult weather conditions. The indirect effect is delayed. Weather anomalies can disrupt the insect development cycle, resulting in smaller population sizes. Those *past event anomalies* have been carefully selected and used to predict flying insect biomass in Müller et al., 2024. We computed weather anomalies by first extracting mean temperature and cumulative precipitation from the E-OBS dataset and then subtracting the reference values from the period 1980-2009. For sampling day anomalies we used a monthly reference value. We defined past event anomalies in the same manner as Müller et al., 2024. If the Spipoll collection was made between May of year N and April of year N+1 we estimated anomalies: (1) of April N-1, to consider the survival of the adults that laid eggs the year before, (2) of the sampling month one year before, to describe the conditions during the mating or the egg laying period, (3) of November N-1 to March N to account for the survival during the last winter, (4) of April N, for the development of egg, larvae of pupae. The reference period is April 1980 to 2009 for (1) and (4), the sampling month 1980 to 2009 for (2) and January, February, March, November and December 1980 to 2009 for (3). To avoid calculating weather anomalies based on data from after the sampling date, insects in collections made between January and April were considered surviving imagos from the previous year. Extraction periods are detailed in Table A1. For both bioclimate and weather anomalies variables, values were extracted at the sampling locations with bilinear interpolation from the raster maps using the R packages terra (Hijmans et al., 2020) and eobs.climate.and.weather.extraction (v1.0.0) (Cohen, 2026).

#### Sampling conditions

Immediate sampling conditions gather variables known to explain pollinators’ activity (Baldock et al., 2011; Vicens and Bosch, 2000). It refers to information entered by the participant at the beginning of the observation session: hour of the sampling, cloudiness, windiness and whether or not the flower bed lies in the shade. Cloudiness can range from 0 to 25%, 25 to 50%, 50 to 75%, or 75 to 100%. Windiness can be none, light and steady, light and irregular, strong and steady, or strong and irregular.

#### Observer effect

The Spipoll program gathers observers with diverse photographic or entomological abilities but also unequal engagement levels, ranging from one-time participants to highly active users. This results in high variability in skills and behaviors, which can lead to incomplete sampling. We used four variables to characterize an *observer effect*: (1) the number of previous collections made by the observer, to account for experience; (2) the total number of collections, including those after the collection in question, to account for persistence, i.e., affinity with the monitoring program; (3) whether the smartphone application was used to photograph the insects, to account for material; and (4) observer identity, to account for residual individual behavior.

### Model structure and variable selection

#### Generalized additive Poisson regression models

For a Spipoll collection we define *Y* as the observed richness of interactions, *G* as the genus of the sampled plant and *{X*_season_, *X*_landscape_, *X*_climate_, *X*_weather_, *X*_sampling_, *X*_observer_*}* as the sets of available variables that define the context of the collection susceptible to influence the observed interaction richness. Let also *E* = *{*season, landscape, climate, weather, sampling, observer*}* be the set of studied groups of variables described in the previous section, and *F* be the set of studied plant genera. Any subset of *E* is noted *C* in the following sections. We modeled the expected value of the observed interaction richness as a function of the groups of explanatory variables described in the previous section (environmental drivers and observer effect). We chose a generalized additive model (Hastie and Tibshirani, 1986) with a Poisson distribution using the R package mgcv (Wood, 2000) to account for both linear and non-linear effects.

We proposed multiple models based on the available prior information on the collection that can be of two types, depending on the data used for parameters estimation:

*•* the models fitted on unspecified plants, where parameters are estimated on the entire selected dataset regardless of the plant genus:

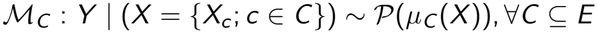

*•* the models fitted on a specific plant, where parameters are estimated on the dataset successively filtered by plant genus:

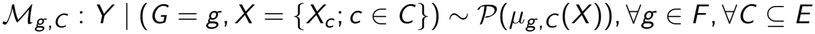

#### Forward stepwise selection with VIF constraint

Variable selection was performed to limit the number of parameters to prevent overfitting and over estimating the impact of a group; but also to prevent multicollinearity and thus facilitating model convergence. Successive selections were made for the *bioclimate*, *weather anomalies*, and *landscape composition* groups. The selection of *bioclimate* variables allowed us to choose from among the 19 BIOCLIM variables that showed redundant information. Before the selection we added variables to the *weather anomalies* group: absolute values of each anomaly to dissociate the strength of the effect from its direction (colder or hotter, drier or wetter) and product between temperature and precipitation for each period. Selection was made between 25 variables. The selection of *landscape composition* variables aimed at jointly finding a specific composition for each buffer size (levels of land use classes to use). It was treated distinctively from the other groups to account for the compositional nature of the data. We did not perform selection for the *season*, *sampling conditions* and *observer effect* groups as they contained a small number of variables (respectively 1, 4 and 4).

The general idea of the selection was to model the interaction richness with one group only and then select the best set of variables with a forward stepwise subset selection (Efroymson, 1960) based on the Akaike information criterion or AIC (Akaike, 1973). As all the variables were modeled as linear effects, we used Poisson generalized linear models. The forward selection was slightly modified to avoid multicollinearity. We started with an empty subset of variables and iteratively chose the model with one additional variable with the lowest AIC. When choosing for the new variable to include in the current subset we checked that none of the candidate model predictors had a Variance Inflation Factor or VIF superior to 5, otherwise the model was discarded. The selection process was stopped when no additional variables could be added to the subset without inducing multicollinearity. Finally, the subset that was selected was the one associated with the model that had the lowest AIC.

#### Adaptation for compositional landscape data

As the landscape variables had a specific compositional structure, the variable selection process was adapted not to select the best subset of variables but the best partitionings, i.e. the best match between level 1, 2 and 3 land use classes. The initial set of variables was the three buffers described with the more general nomenclature (5 level 1 categories for each buffer). Instead of adding one variable to the currently selected ones, we split one CORINE Land Cover class into all its subclasses. The next chosen partitions were the ones with the lowest AIC that did not induce multicollinearity. For all of the computed models, we performed ILR (isometric log ratio) transformations (Egozcue et al., 2003) for the three partitions (1 m, 250 m and 1000 m radius). The model with the lowest AIC gives the selected partitions. Table 1 details key steps of the process and shows the selected partitions. ILR transformations of the three selected partitions were used in the final models.

**Table 1.**
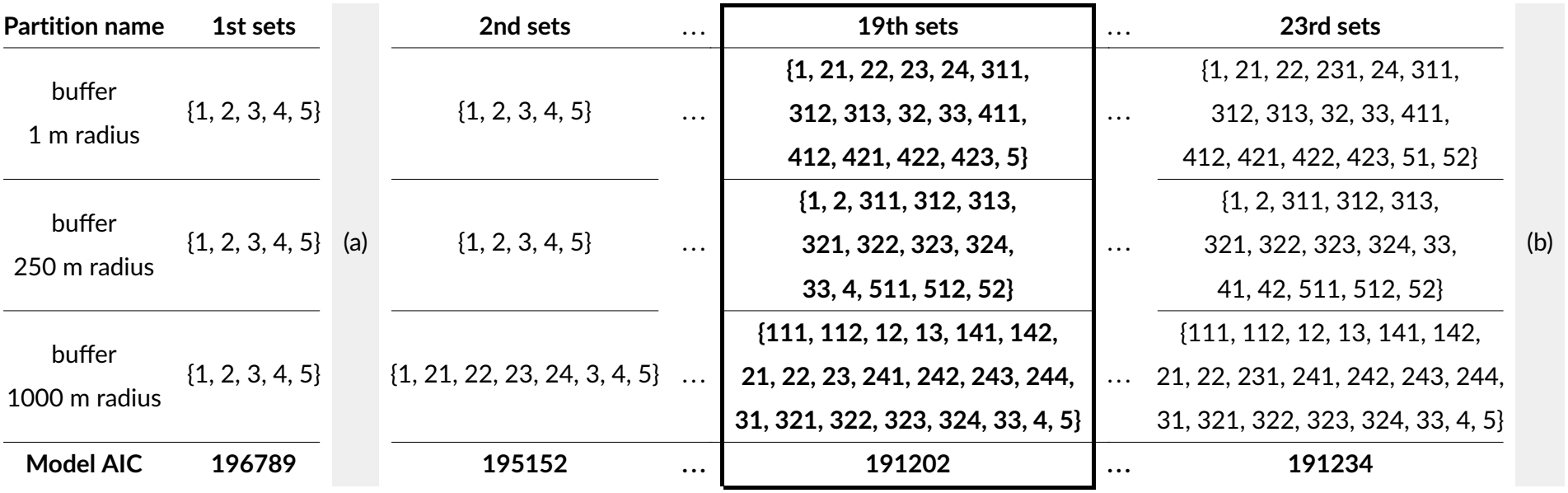
Key steps of the landscape composition variable selection process, the selected partitions are framed with a bold line. The codes refer to the CORINE Land Cover nomenclature: 1 to 5 are the first level classes, two- and three-digit numbers indicate the second- and third-level classes, respectively. *Additional remarks:* (a) - fifteen models are tested (one for each possible class expansion) to find the second step sets; (b) - selection stops when no more expansion is possible without inducing multicollinearity

| **Partition name** | **1st sets** | (a) | **2nd sets** | … | **19th sets** | … | **23rd sets** | (b) |
|---|---|---|---|---|---|---|---|---|
| buffer<br>1 m radius | {1, 2, 3, 4, 5} |  | {1, 2, 3, 4, 5} | … | **{1, 21, 22, 23, 24, 311, 312, 313, 32, 33, 411, 412, 421, 422, 423, 5}** | … | {1, 21, 22, 231, 24, 311, 312, 313, 32, 33, 411, 412, 421, 422, 423, 51, 52} |  |
| buffer<br>250 m radius | {1, 2, 3, 4, 5} |  | {1, 2, 3, 4, 5} | … | **{1, 2, 311, 312, 313, 321, 322, 323, 324, 33, 4, 511, 512, 52}** | … | {1, 2, 311, 312, 313, 321, 322, 323, 324, 33, 41, 42, 511, 512, 52} |  |
| buffer<br>1000 m radius | {1, 2, 3, 4, 5} |  | {1, 21, 22, 23, 24, 3, 4, 5} | … | **{111, 112, 12, 13, 141, 142, 21, 22, 23, 241, 242, 243, 244, 31, 321, 322, 323, 324, 33, 4, 5}** | … | {111, 112, 12, 13, 141, 142, 21, 22, 231, 241, 242, 243, 244, 31, 321, 322, 323, 324, 33, 4, 5} |  |
| **Model AIC** | **196789** |  | **195152** | … | **191202** | … | **191234** |  |

#### Selected variables

The selected variables composing each group are summarized in Table 2. *Day of the year* and *time of the collection* were considered as cyclic cubic splines, *observer experience* as a thin-plate spline and *observer identity* as a random intercept. As the effective degree of freedom of the splines varied from one genus to the other in the models trained on specific genera, the k parameters (basis dimension) were chosen to be large enough for any case.

**Table 2.** Summary of the groups of variables used in the generalized additive models (GAM). The last column shows how each variable is accounted for in the models.

| **Groups of variables** | **Selected variables** | **Type of effect** |
|---|---|---|
| Season | day of the year | Cyclic Cubic Spline |
| Landscape composition | **1 m:** ILR transformation of 1m radius buffer composition (15 variables) | Linear |
|  | **250 m:** ILR transformation of 250m radius buffer composition (13 variables) | Linear |
|  | **1000 m:** ILR transformation of 1000m radius buffer composition (19 variables) | Linear |
| Bioclimate | BIO3: Isothermality | Linear |
|  | BIO6: Min Temperature of Coldest Month | Linear |
|  | BIO8: Mean Temperature of Wettest Quarter | Linear |
|  | BIO9: Mean Temperature of Driest Quarter | Linear |
|  | BIO10: Mean Temperature of Warmest Quarter | Linear |
|  | BIO13: Precipitation of Wettest Month | Linear |
|  | BIO18: Precipitation of Warmest Quarter | Linear |
| Weather anomalies | **past events:** |  |
|  | temperature anomaly of April of the previous year | Linear |
|  | precipitation anomaly of April of the previous year | Linear |
|  | absolute value of precipitation anomaly of April of the previous year | Linear |
|  | temperature anomaly same month of the previous year | Linear |
|  | absolute value of temperature anomaly same month of the previous year | Linear |
|  | absolute value of precipitation anomaly same month of the previous year | Linear |
|  | temperature anomaly * precipitation anomaly same month of the previous year | Linear |
|  | temperature anomaly of the winter of the current year | Linear |
|  | absolute values of temperature anomaly of the winter of the current year | Linear |
|  | absolute values of precipitation anomaly of the winter of the current year | Linear |
|  | temperature anomaly * precipitation anomaly of the winter of the current year | Linear |
|  | absolute value of temperature anomaly of April of the current year | Linear |
|  | precipitation anomaly of April of the current year | Linear |
|  | absolute value of precipitation anomaly of April of the current year | Linear |
|  | temperature anomaly * precipitation anomaly of April of the current year | Linear |
|  | **sampling day:** |  |
|  | temperature anomaly of the day of the sampling | Linear |
|  | precipitation anomaly of the day of the sampling | Linear |
|  | absolute value of precipitation anomaly of the day of the sampling | Linear |
|  | temperature anomaly * precipitation anomaly of the day of the sampling | Linear |
| Sampling conditions | time of the collection | Cyclic Cubic Spline |
|  | windiness | Categorical |
|  | cloudiness | Categorical |
|  | flower in the shade | Binary |
| Observer effect | **experience:** number of collections before the sampling | Thin-plate Spline |
|  | **persistence:** log(total number of collections) | Linear |
|  | **material:** smartphone app used to picture the insect | Binary |
|  | **identity:** user identifier | Random intercept |

### Quantifying the importance of groups of variables

#### Introducing Shapley values

We evaluated the importance of each group of variables by fairly partitioning the variation explained by the models using Shapley values (Shapley, 1951). Shapley values were introduced in game theory where a score or a gain must be distributed between cooperating players. In this setting the score is the deviance explained by the models fitted on a specific plant genus and the players are the groups of variables. This approach is closely related to variation partitioning (Borcard et al., 1992), LMG indices (Lindeman et al., 1980) or dominance analysis (Budescu, 1993). The adaptation to GAM was described by (Lai et al., 2024). In recent years, Shapley values gained in popularity as they can also be used to estimate feature importance for local predictions to explain machine learning models (Lundberg and Lee, 2017; Štrumbelj and Kononenko, 2010).

#### Explained deviance as reference metric

We want to evaluate the importance of each group of variables as predictors of the observed richness of interactions. These relative importances are derived from how well it can explain the variation in the data. As we use generalized additive models, the variation within the data cannot be described by its variance (as it depends on the variables *X*) but can be described by the deviance *D*(*y* , *µ*^), proportional to the difference between the log-likelihood of the saturated model (one parameter for each data point) and the model of interest.

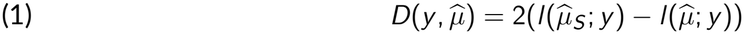

where *y* is the set of observations of the response variable (here the richness of interactions), *µ*^ is the vector of the Poisson distribution parameters, estimated by maximisation of the log-likelihood *l*(*µ*^; *y*) and *l* (*µ*^*_S_* ; *y*) is the log-likelihood of the saturated model.

The reference metric used to measure the contribution of the variables is the part of explained deviance (McFadden, 1972), also known as pseudo R² and it is later referred to as *α*(*y* , *µ*^).

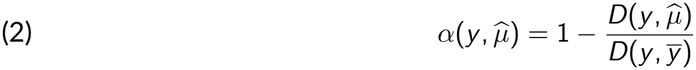

where *D*(*y* , *µ*^) is the deviance of the fitted model, and *D*(*y*, *ȳ*) is the deviance of the null model (only one parameter).

#### Shapley values across variable groups

For each one of the studied plant genera, we want to describe the deviance explained by the most informed model as the sum of the contributions of the groups of variables. To evaluate the contribution of one group *c* to the explained deviance, the general idea is to compare the deviance explained by the model where the group is present to the deviance explained by a model where the group is absent. As the groups of variables are not independent from one another (see Figure A4), the individual contribution (model fitted on one group vs null model) can be overestimated as the group of interest explains information shared with other groups and the marginal contribution (model fitted with every group vs model fitted with every group but the one of interest) can be underestimated as the information was redundant and already explained by the other groups. To account for the covariations between groups, the contribution is evaluated using Shapley values of the explained deviance, that is to say the mean of the specific contribution of the group on interest in every group combination.

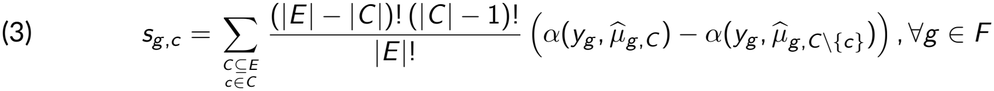

Calculating theses values requires to estimate the model parameters for every combination of groups of variables (2^6^ = 64 combinations for each plant genus). By construction, the Shapley values sum to the explained deviance of the full model (efficiency property):

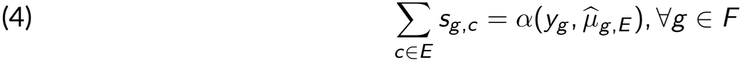

We used statistical testing with a nonparametric block design to analyze the distributions of the Shapley values for the 20 plant genera. We chose a Friedman rank sum test (Friedman, 1937) to test for similarities between groups of variables and a Nemenyi test (Nemenyi, 1963) pairwise post hoc tests, calculated with the R package PMCMRPlus (Pohlert, 2018).

#### Owen values for finer-grained subgroups

We further detailed variable contributions at a finer-grained scale by subdividing some of the groups into subgroups and comparing their relative importance. For this we use Owen values (Owen, 1977) which are an extension of Shapley values for pre-established coalitions of players. Owen values are the Shapley values between subgroups, not on the explained deviance but on the Shapley value of the group calculated beforehand. For a given plant genus *g* and a variable group *c* divided into *k* subgroups noted *{c*_1_, … , *c_k_}*, Owen values satisfies the property:

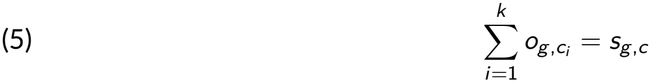

where *o_g_*_,*c*_*_i_* is the Owen value for the subgroup *c_i_* and the plant genus *g* , *s_g_*_,*c*_ is the Shapley values for the group *c* and the plant genus *g* . It can be noted that when equation (5) is injected into equation (4), we preserve a partitioning of the explained deviance.

We computed Owen values in various situations to find out :

*•* At what spatial scale does the landscape composition have the largest effect?

*E*_1_ = *{*season, *{*buffer 1 m, buffer 250 m, buffer 1000 m*}*, climate, weather, sampling, observer*}*

*•* What is the relative impact of the past event and the sampling day weather anomalies?

*E*_2_ = *{*season, landscape, climate, *{*sampling anomalies, past events anomalies*}*, sampling, observer*}*

*•* Which mechanism dominates the observer effect?

*E*_3_ = *{*season, landscape, climate, weather, sampling, *{*experience, persistence, material, identity*}}*

#### Sensitivity to observer control

In order to test the consequences of omitting the observer effect control, we recalculated Shapley values of the groups of variables without the observer effect (*E ^′^* = {season, landscape, climate, weather, sampling*}*) and compared them to their original values. The focus was on whether the ecological interpretations had changed.

### Quantifying the marginal effect of plant identity

In order to measure plant generalization at the genus level, we define for each collection the marginal effect of knowing the plant identity. It is given by the following ratio:

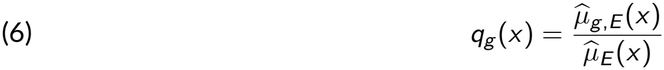

where *g* is the plant genus of interest, *x* the set of variables for a given collection made on this plant genus, *µ̂*_*g*,*E*_ (*x*) the prediction made with the model fitted on this specific genus with every environmental variable and *µ̂*_*E*_ (*x*) the prediction made with the model fitted on unspecified genera with every environmental variable.

When *q_g_* (*x*) *>* 1, knowing the genus of the plant on which the collection was made leads to predict a higher richness of interaction than just knowing its environment: in the condition of the collection, the plant genus is more generalist than an average over all the plants. When *q_g_* (*x*) *<* 1, knowing the genus of the plant on which the collection was made leads to predict a lower richness of interaction, the plant genus is less generalist (more specialist). For each plant genus, we explored the distribution of these local ratios on the associated Spipoll collections. The most generalist plants have the highest average ratio, whereas the most specialist plants have the lowest.

## Results

### Relative importance of groups of variables on plant generalization

#### Shapley and Owen values of the explained deviance

Looking at the Shapley values of the groups of variables to assess their relative importance (Figure 2a), we found that the *observer effect* is by far the most explanatory of the observed interaction richness for all plant genera (Figure 2c). It has the highest mean score (39.3% of explained deviance, see Figure 2b). On average, *landscape composition* (8.7%) is the second most explanatory group followed by *season* (6.2%). *Weather anomalies* (3.7%) and *sampling conditions* (3.3%) show both low scores and similar ranking. *Bioclimate* (2.9%) appears to be least important for plant generalization prediction. The Friedman rank sum test rejected similarities between groups (Friedman chi-squared = 76.771, df = 5, p-value = 3.97e-15). The Nemenyi all-pairs post hoc test revealed that no group was significantly different (p-value threshold = 0.05) from all of the others but drew a clear hierarchy (*observer effect* is not significantly different from *landscape composition*, which is not significantly different from *season*, which is not significantly different from *weather anomalies* and *sampling conditions* which are not significantly different from *bioclimate*). The finer-grained analysis with Owen values (Figure 2b) showed that: (1) the landscape composition within a 1000 m radius explained twice as much deviance as the composition within a 250 m or 1 m radius (*1000 m*: 53%, *250 m*: 26% and *1 m*: 21%), (2) the weather anomalies values is mainly driven by past events (*past events*: 82%, *sampling day*: 18%), (3) the random effect on the *observer identity* is the most important contributor to the observer effect value (74%) followed by *experience* (17%), *program persistence* (8%) and *material* (1%).

**Figure 2.**
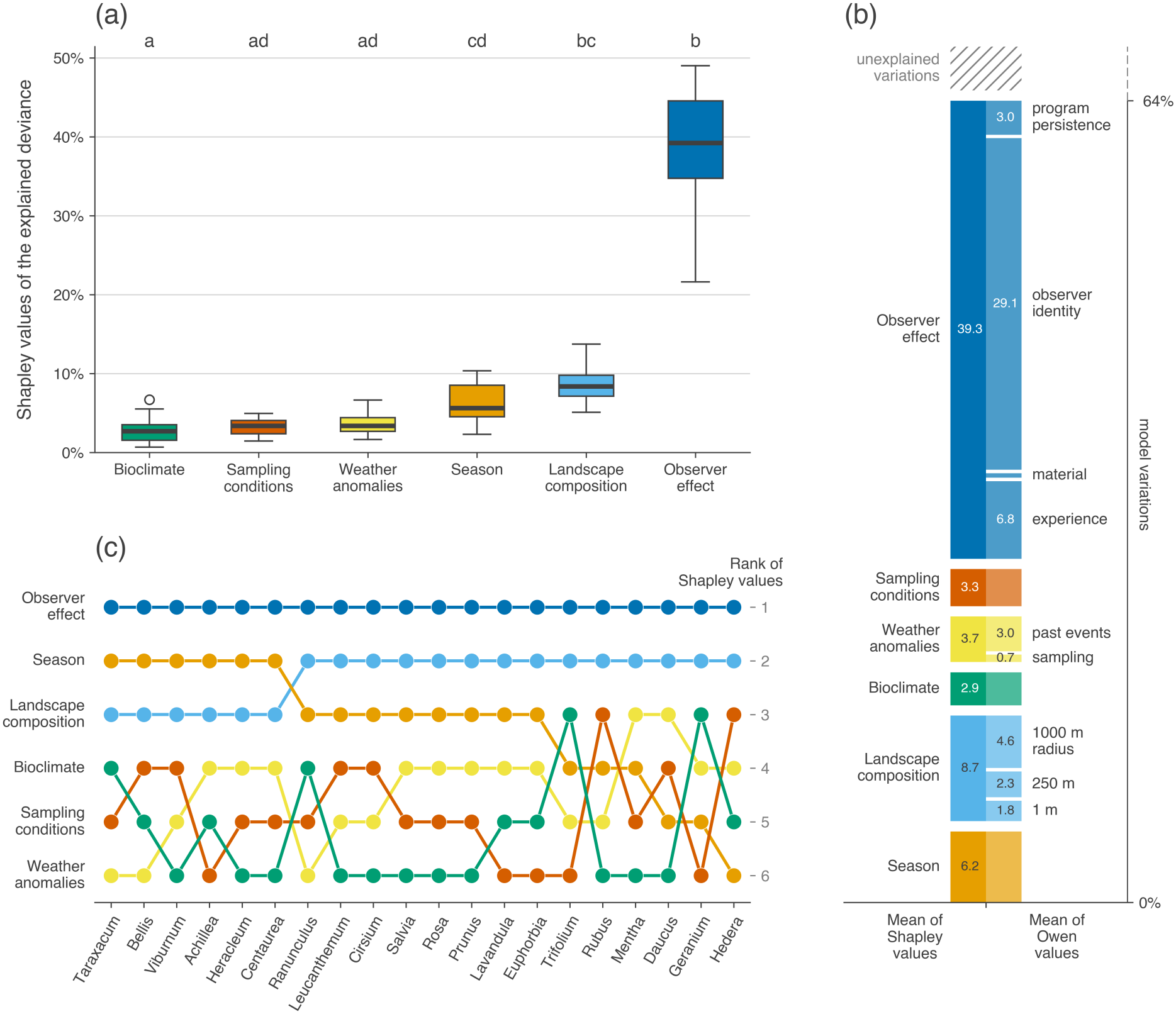
(a): boxplot of the Shapley values of the explained deviance for each group of variables or the 20 most sampled plant genera. Midlines show the medians of the distributions, boxes range from the first to the third quartile, and whiskers extend to the farthest point within 1.5 times the interquartile range from the box boundaries.; (b): stacked barplot of the Shapley (left) and Owen values (right). Values are averaged over the 20 plant genera and variables are described in Table 2; (c): Rankings of the Shapley values for each group of variables. The plants are sorted from left to right to improve readability

#### Importance of controlling for the observer

To assess the effect of controlling for the observation process on our results, we removed the *observer effect* group of variables from all the models and recalculated the Shapley values of the explained deviance. Overall, values were higher but the relative importance of the groups remained the same (Figure 3). The values of the *landscape composition* group rose the most (+3.8% on average), and the other groups showed a similar increase (around 1%). The Nemenyi all-pairs post hoc test (Table A3) revealed that the ranking was similar, with the exception of *landscape composition* and *season* that were now significantly different from one another.

**Figure 3.**
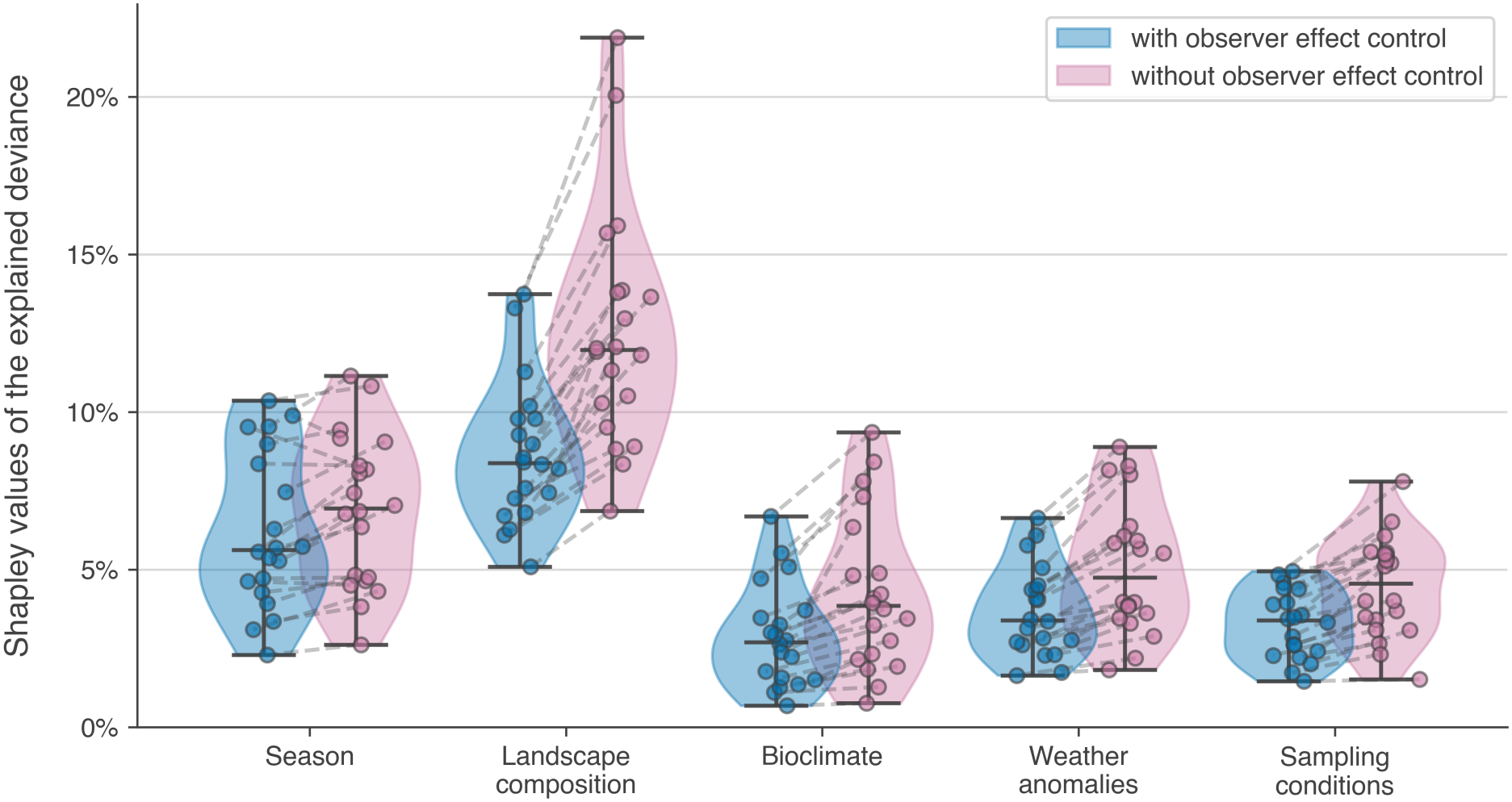
Shapley values of the explained deviance when controlling for the observer effect (in blue) and not controlling (in pink). Horizontal lines of the violin plots show maximum, median and minimum values. Values calculated for the same plant genus and the same group of variables are linked together with a dashed line

### Marginal effect of plant identity

Looking at the effect of plant genus by calculating marginal prediction ratios between the model trained on a specific genus and the one trained on unspecified genera, we found that among the 20 most sampled genera, the most generalist genera were *Heracleum* (hogweeds), *Leucanthemum* (daisies) and *Hedera* (ivies) and the most specialist genera were *Geranium*, *Trifolium* (clovers) and *Salvia* (sages). For all plant genera, we found data points in their distribution having ratios below and above 1, suggesting that depending on the environmental context a plant can have both a more specialist or more generalist behavior than average (Figure 4).

**Figure 4.**
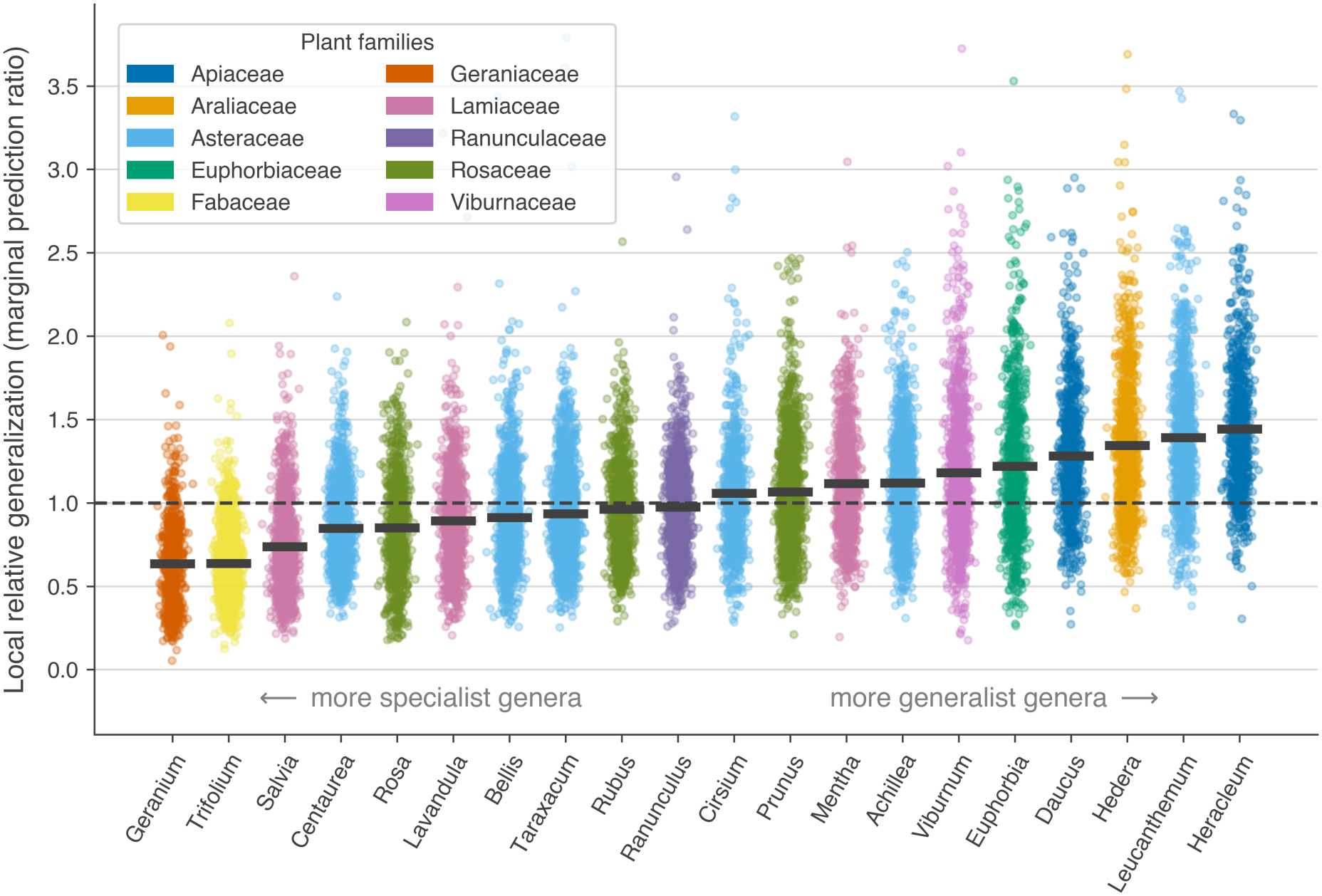
Marginal prediction ratios on plant genera. Each point is a Spipoll collection for which the interaction richness is predicted both with and without knowing the sampled plant genus. A data point where the ratio between the two predictions is high signifies that the richness is under-estimated when the plant genus is unknown and reflects an intrinsically more generalist plant. The bold black lines show the mean of the collection distribution for each plant genus. Plants are sorted from the more specialist (lowest mean, left) to the more generalist (highest mean, right). Colors show plant families

## Discussion

### Importance of the environmental drivers of plant generalization

Using a large dataset of interactions between flower-visitors and 20 common flower-plant genus sampled across France, our analysis establishes a ranking of the environmental drivers of plant generalization, with landscape composition and season being the most influential ones, followed by weather anomalies, sampling conditions and bioclimate. To our knowledge, drivers of flower-visiting interactions are mainly assessed through the lens of pollinator population declines (Potts et al., 2010) and large scale conclusions are reached through meta-synthesis (Halsch et al., 2025; Sánchez-Bayo and Wyckhuys, 2019) or expert assessments (Dicks et al., 2021). In our case, the large quantity of Spipoll data allows analysing macroscopic variations of plant generalization at a nationwide scale in a single study, providing an homogenous quantification of driver importance. We managed to take into account the complexity of the phenomena at stake (great number of variables of different kinds, covariations between the drivers) while keeping the results easily interpretable at various levels (groups and subgroups of explanatory variables). While we quantified the drivers of the spatio-temporal variations in plant generalization, we still expect to find consistency with the drivers of population declines which are identified to be, in order, changes in habitat quality, pollution, biological pest and pathogens and climate change (Müller et al., 2024).

We found that *landscape composition* was the most important environmental driver (Figure 2), ranking first for 14 of the 20 most sampled plant genera and second for the rest (see Figure 2c). Landscape composition indeed determines nesting sites and resources availability and quality (Porcher and Fontaine, 2019), this because it correlates with many human activities identified as having an effect on insect populations such as urbanization (Geslin et al., 2016), intensive agriculture (Kennedy et al., 2013) or pesticide use (Brittain et al., 2010). A finer-level analysis of the landscape composition effect (see Figure A2) further indicated that landscapes with high proportion of artificialized areas were associated with a lower plant generalization, this for all plant genera. This ranking with artificial areas appearing more detrimental to plant generalization than agricultural areas is consistent with studies previously conducted on the Spipoll dataset (Deguines et al., 2012; Desaegher et al., 2023) but may appear to contrast with the view that intensive agricultural practices are an important driver of the decline of pollinator communities (Hirayama et al., 2025). However, this contrast may only be apparent as our analysis does not discriminate among the various agricultural landscapes and associated practices and that areas with intensive practices are less likely to be sampled by the volunteer community. Our result could therefore be interpreted as agricultural areas having a high potential to host diverse flower visitor communities. The calculated Owen values showed that the landscape description of 1 kilometer around the sampling site had a greater effect than shorter range compositions (Figure 2). This may relate to flower visitor home ranges that are known to vary, with short range for bees except honey bees and larger range for syrphids (Bergholz et al., 2022; Meyer et al., 2009; Steffan-Dewenter et al., 2002). However, the scale at which landscape affects the most plant generalization may also relate to the scale at which landscape related perturbations affect plant-pollinator interactions.

Our quantification revealed that, on average, variations in plant generalization due to landscape composition are slightly greater than seasonal variations within the flowering period (*season* group). Nevertheless, season is the main environmental driver for six plant genera out of twenty (Figure 2c). For a few plant genera, such as *Daucus*, *Geranium*, and *Hedera*, season is one of the least important groups of variables. These plants have a brief flowering period during which generalization remains consistent (see Figure A3).

In line with the previous studies on the drivers of insect population declines (Dicks et al., 2021; Halsch et al., 2025; Sánchez-Bayo and Wyckhuys, 2019), we found that climate change related variables (*weather anomalies* group of variables) had a notable but small effect compared to landscape related variations in our 15 years time window. Surprisingly we found that *past event* anomalies were playing a greater role than anomalies at the sampling date for plant generalization. Discussions around the explanatory power of weather to predict insect biomass (Duchenne and Fontaine, 2024; Hallmann et al., 2025; Müller et al., 2024) underlined the fact that weather during sampling was predominant over past weather conditions in driving interannual variability in insect biomass. Besides not measuring the same metrics, few differences can explain this result. First, for sampling conditions, we considered weather anomalies whereas Müller et al., 2024 used the raw values which covariate with the season, making the attributed effect more difficult to interpret. Further, while insect biomass was sampled using malaise traps that are trapping insects in all weather conditions, the Spipoll sampling is heavily biased towards favorable weather conditions as the volunteers are less likely to participate when it is raining, too cold, too hot or when they expect that they will not see any insects outside.

We found bioclimate to be the least important environmental driver of plant generalization. That is to say that for a given plant genus, we only expect the observed interaction richness to slightly vary between different climatic areas. This result might be surprising as bioclimatic variables are known to be good predictors of species distributions (Barbet-Massin et al., 2013; Medley, 2010; Villemant et al., 2011). When considering that flower-visitors assemblages vary along a bioclimatic gradient (Michez et al., 2025), the low variation of generalization within the plant climatic niche might be explained by interaction rewiring (Hervías-Parejo et al., 2023).

### Generalization or specialization of plant genera

We measured plant generalization throughout France by calculating the marginal effect of plant identity after accounting for environmental and observational effects (Figure 4). To our knowledge, plant generalization is mainly studied at the scale of local pollination networks or across multiple local pollination networks (Sahli and Conner, 2006; Xiao et al., 2017). With our approach using the Spipoll dataset, we provide a quantification of plant generalization independent of local conditions that might be relevant for practitioners aiming to restore plant pollinator communities as generalist species are known to be key to the nested structure of pollination network (Bascompte et al., 2003).

As the marginal effect reveals how suitable a plant is to interact with multiple insect species once environmental drivers have been considered, we interpret it as resulting from the effect of floral traits; more precisely, from their potential to match with various local flower-visitor communities (Eklöf et al., 2013). Indeed, floral morphology is known to to be related to the composition of flower-visitors (Desaegher et al., 2018; Fenster et al., 2004): with the exception of *Leucanthemum* and *Euphorbia*, the most generalist genera seem to share either an umbel inflorescence (*Heracleum*, *Hedera*, *Daucus*) or a corymb structure (*Achillea*, *Viburnum*, mostly *tinus*, see Figure A1). The wide spectrum of insect visitors of such plants has already been reported and related to their open flower morphology making easy access to floral resources (see Ollerton et al., 2007 for *Hedera helix* and *Daucus carota*, Zych, 2007 for *Heracleum sphondylium*). We also observed that plant genera with a tubular corolla are either ranked towards the most specialist (*Salvia*, *Centaurea*, *Lavandula*) or at an average generalization (*Cirsium*, *Mentha*). However, morphological traits favoring resource accessibility may not be the only mechanism at stake as *Bellis* and *Leucanthemum* share a similar morphology but a very different generalization, and the most specialist genus of the study, *Geranium*, have open flowers. This is in line with studies showing that pollination syndromes are poor predictors of flower visitors (Ollerton et al., 2009) and that flower openness alone does not predict generalization level (Olesen et al., 2007).

### Heterogenous observation process

The *observer effect* was by far and for every plant genus, the most important group of variables explaining the variations of plant generalization (Figure 2). It underlines the high variability of the sampling process within the Spipoll program even though it follows a standardized protocol. Among the variables composing the group, the *observer identity*, taken into account with a random effect, was the main contributor. Inter-observer variability could be explained by many aspects such as preferences in field practice, attention and reporting behaviour, motivation or entomological interest that we could not capture with the other variables describing the observation process. Nonetheless, beside the *observer identity* effect, our analysis further confirm that accounting for *observer experience*, the fact that observer skills to sample flower visitor increases with their participation to the program, substantially increase the model performances, as already shown by previous studies (Anakok et al., 2025; Deguines et al., 2018).

The small *material* effect we found is probably underestimated, as the Spipoll volunteers themselves pointed it out as a source of potential bias. We only knew whether pictures came from the smartphone application, so differences such as between compact and macro-equipped reflex cameras could not be accounted for.

While accounting for the observer effect improved model fit (pseudo R²), it did not substantially alter our ecological conclusions (Figure 3), which is consistent with the findings of Johnston et al., 2018 on the eBird citizen science dataset. Observer effects can affect data quality according to observer skills, but in the case of free site selection protocols, can also correlate with the spatial distribution of sampling sites, thus systematic errors can be confounded with the effects of other spatially structured drivers (Bird et al., 2014). In our case, the Spipoll dataset seems resilient to the heterogeneity of observers at first sight because the relative importance of the environmental drivers remains unchanged with and without the observer effect group of variables. Nonetheless, the increase of the Shapley values (Table A3) was not consistent between all of the environmental drivers as the values for *landscape composition* were the most affected. This is explained by the fact that the *observer effect* group and the landscape group share a great part of information (see the pairwise explained deviances between the groups of variables in Figure A4). Spipoll volunteers tend to sample close to home, so they sample in a restricted set of environmental conditions shaped by their immediate surroundings. Therefore, their identity is closely related to the local landscape composition. One should remain cautious when not controlling for the observer effect: the ranking of the drivers did not change because landscape composition is the best predictor of the observed interaction richness but it is also the main confounding factor of the observer effect.

### Limitations and perspectives

Using citizen science data, we proposed a unified approach to plant generalization across mainland France, attributing its explained variation to groups of variables describing environmental drivers and the observation process. Landscape composition emerged as the main environmental driver at the national scale, which calls for closer study of its effects on plant-pollinator communities. The framework could include finer descriptors such as landscape heterogeneity or pesticide exposure, at the cost of much longer computation, and could be extended to interaction richness within the main insect orders. However, because the information shared between groups is split among them rather than modelled mechanistically, estimated contributions should not be read as causal. We also quantified the generalization of twenty common plant genera, an information that could be of interest for restoration projects. Still, this measurement depends on how well the plant niche is sampled by the Spipoll volunteers, so it may be less suitable for less common plants. Finally, programs such as Spipoll offer great opportunities to study large-scale dynamics, but even standardized protocols produce heterogeneous data and the observation process and must be characterized to avoid biased ecological conclusions.

## Acknowledgements

We would like to thank the Spipoll volunteers for their dedicated participation over the past fifteen years, as well as the Pl@ntNet team for granting us access to their image-based plant species identification service.

## Appendix A

**Figure A1.**
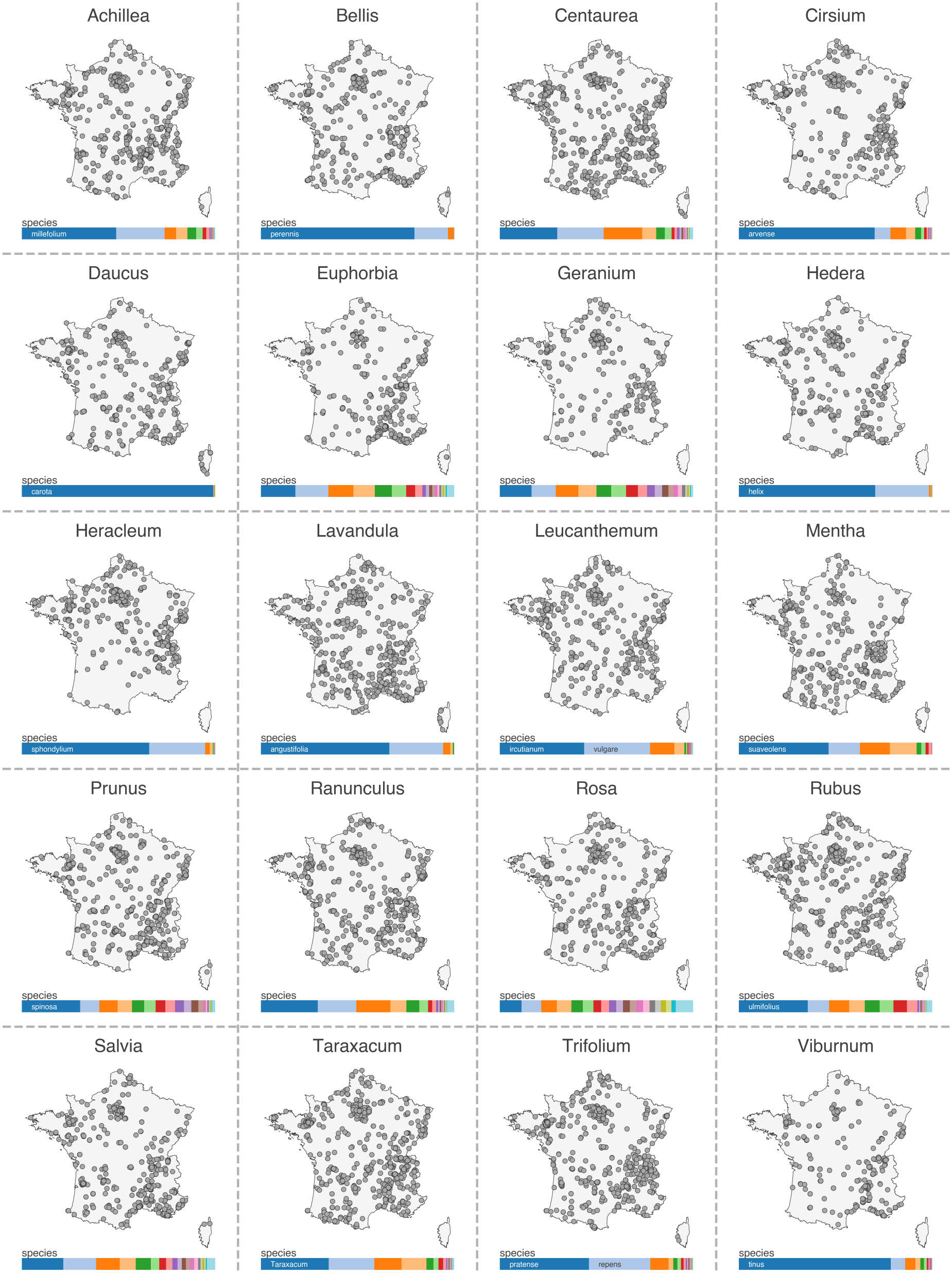
Common plant genera collection locations. Composition in species is measured with the most probable Pl@ntNet species identifications regardless of the associated identification score

## Appendix B

**Table A1.** Periods of calculations for *past events* weather anomalies. *\*aggregation: averaged for temperature and summed for precipitation*

| **Sampling month** | **Previous year April** | **Previous year sampling month** | **Last winter** | **Current year April** |
|---|---|---|---|---|
| January N | April N-2 | January N-1 | November N-2 - March N-1 | April N-1 |
| February N | April N-2 | February N-1 | November N-2 - March N-1 | April N-1 |
| March N | April N-2 | March N-1 | November N-2 - March N-1 | April N-1 |
| April N | April N-2 | April N-1 | November N-2 - March N-1 | April N-1 |
| May N | April N-1 | May N-1 | November N-1 - March N | April N |
| June N | April N-1 | June N-1 | November N-1 - March N | April N |
| July N | April N-1 | July N-1 | November N-1 - March N | April N |
| August N | April N-1 | August N-1 | November N-1 - March N | April N |
| September N | April N-1 | September N-1 | November N-1 - March N | April N |
| October N | April N-1 | October N-1 | November N-1 - March N | April N |
| November N | April N-1 | November N-1 | November N-1 - March N | April N |
| December N | April N-1 | December N-1 | November N-1 - March N | April N |
| **Reference values** | **Agg\* April 80 to 09** | **Agg sampling month 80 to 09** | **Agg Nov - Mar 80 to 09** | **Agg April 80 to 09** |

## Appendix C

**Table A2.** Shapley values distribution descriptive statistics and significant group letters after a Nemenyi post hoc test with the *observer effect* group of variables.

| **Group name** | **mean rank** | **median value** | **mean value** | **value standard deviation** | **group letter** |
|---|---|---|---|---|---|
| Observer effect | 1.0 | 39.2% | 39.3% | 6.6% | b |
| Landscape composition | 2.3 | 8.4% | 8.7% | 2.3% | bc |
| Season | 3.2 | 5.6% | 6.2% | 2.5% | cd |
| Weather anomalies | 4.5 | 3.4% | 3.7% | 1.4% | ad |
| Sampling conditions | 4.8 | 3.4% | 3.3% | 1.1% | ad |
| Bioclimate | 5.3 | 2.7% | 2.9% | 1.6% | a |

**Table A3.** Shapley values distribution descriptive statistics and significant group letters after a Nemenyi post hoc test without the *observer effect* group of variables. Values in parenthesis show differences with Table A2.

| **Group name** | **mean rank** | **median value** | **mean value** | **value standard deviation** | **group letter** |
|---|---|---|---|---|---|
| Landscape composition | 1.1 | 12.0% (+3.6) | 12.5% (+3.8) | 3.8% (+1.5) | b |
| Season | 2.6 | 6.9% (+1.3) | 6.9% (+0.7) | 2.4% (-0.1) | c |
| Weather anomalies | 3.45 | 4.8% (+1.4) | 5.1% (+1.4) | 2.1% (+0.7) | ac |
| Sampling conditions | 3.85 | 4.6% (+1.2) | 4.5% (+1.2) | 1.6% (+0.5) | ac |
| Bioclimate | 4 | 3.9% (+1.2) | 4.2% (+1.3) | 2.5% (+0.9) | a |

## Appendix D

With an approach similar to Equation 6, we explore the marginal effect of landscape composition to identify the environment (urban, agricultural or semi-natural) where plants are the most generalist also the marginal effect of season to assess variations of generalization through the year (flower-visiting interaction phenology). For each collection we define the marginal effect of a group of variable *c* by the ratio:

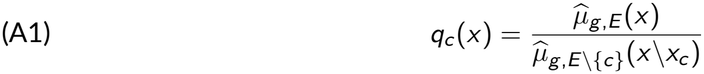

where *x* is the set of variables for a given collection, *x_c_* the group of variables of interest, *g* the plant genus on which the collection was made, *µ̂*_*g*,*E*_ (*x*) the prediction made with the full model and *µ*^*_g_*_,*E*_*_\{c}_*(*x\x_c_*) the prediction made with the model calibrated without *c*. When *q_c_* (*x*) *>* 1, it means that the collection was made in more generalist conditions than average regarding the group of interest, when *q_c_* (*x*) *<* 1 conditions lead to a more specialist behavior. To explain these ratios, their distributions can be seen through an interpretative framework to identify situations where the plant has a more generalist or specialist behavior than average. For the interpretative framework of landscape composition, we categorised collections where more than 60% of the 1-kilometre-radius buffer was classified as ’1’ by CORINE Land Cover as urban-dominated areas. In the same way we also defined agricultural-dominated areas (class ’2’) and semi-natural-dominated areas (class ’3’). For the season effect, we used the variable day of the year as an interpretative framework. This method could easily be applied to other groups of variables and interpretative frameworks.

**Figure A2.**
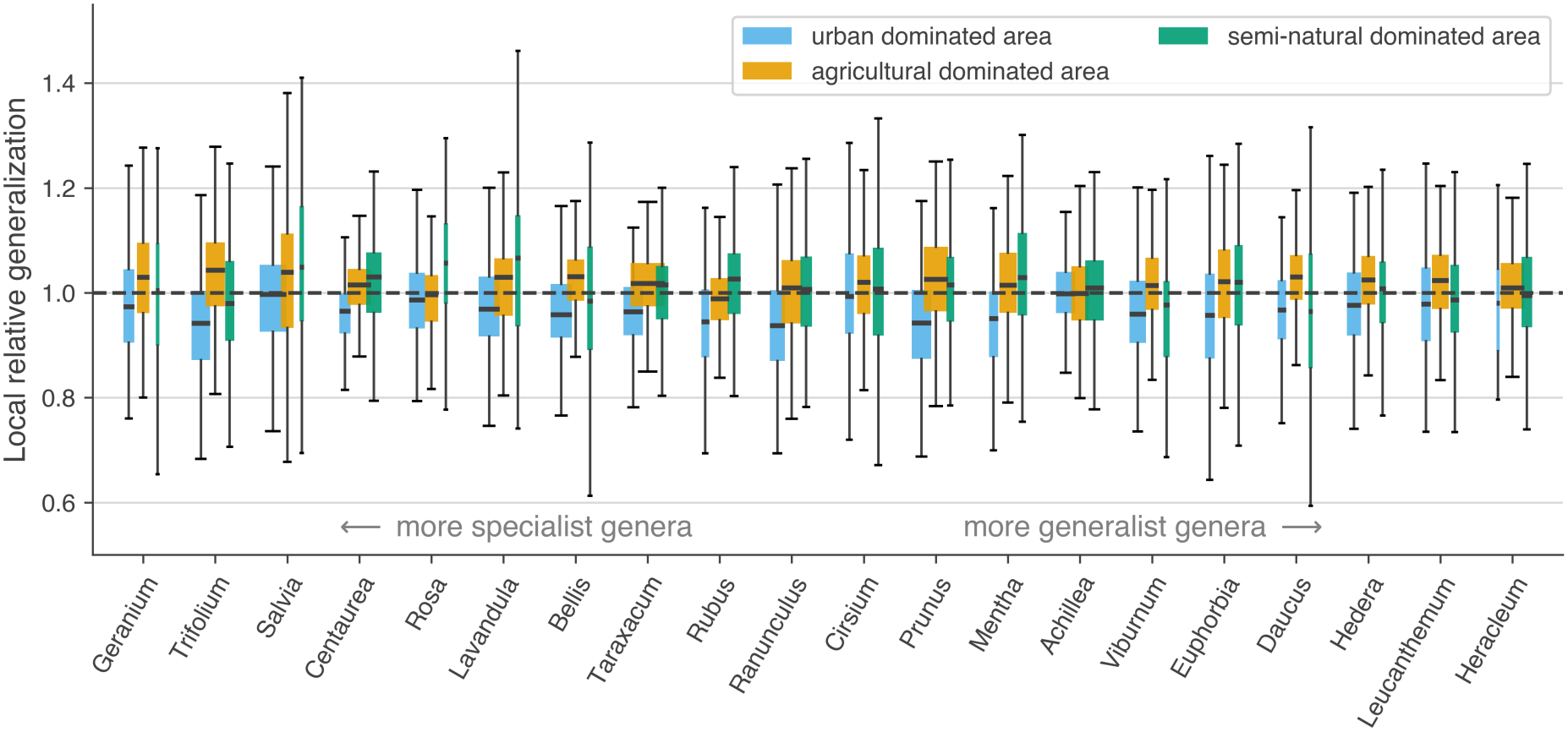
Boxplots of the collection’s landscape composition marginal prediction ratio for each plant genus. Blue boxes are for collections where urban areas represent 60% or more of the 1000 m radius buffer (named urban dominated areas, based on the first level of CORINE Land Cover). Orange boxes and green boxes are respectively composed of collections in agricultural and semi-natural dominated areas. Box widths are proportional to the number of considered data points. Genera are sorted left to right from the most specialist to the most specialist, according to the ranking established in Figure 4. Boxes range from the first to the third quartile, and whiskers extend to the farthest point within 1.5 times the interquartile range from the box boundaries. Midlines show the means of the distributions, outliers are not shown for readability

Marginal effect of *landscape composition* show that for all plant genera, being in an urban dominated area (more than 60% of the landscape composition in a 1000 m radius buffer around the sampling location is associated with urban land classes) tend to be associated with a lower interaction richness on average, especially for *Prunus*, *Ranunculus* and *Trifolium* (Figure A2). For more than half of the studied genera, plants within an agricultural dominated landscape appeared to be more generalist behavior than in semi-natural-dominated areas, although these conclusions should be interpreted with caution given the small number of data points in the latter category.

Marginal effect of *season* (*day of the year*) varies greatly among plant genera, revealing distinct phenologies of plant generalization (Figure A3). Most genera are most generalist in the middle of their flowering season and more specialist at its edges. Some show bimodal patterns instead, such as *Rosa* and *Taraxacum*, whose autumn peak is as high as its spring peak despite a lower sampling density. These variations do not seem related to season length: *Trifolium* and *Geranium* remain stable over much of the year, whereas *Leucanthemum* and *Euphorbia* fluctuate within a short period. The sampling dates can be used as a proxy of the flowering phenology, but they may be slightly biased towards periods of visiting activity, as observers are less likely to spend 20 minutes staring at flowers without insects. Sampling dates can serve as a proxy for flowering phenology, but they may be biased towards periods of insect activity, as observers are unlikely to spend 20 minutes watching flowers without visitors. For most genera, the peak of interaction richness coincides with the peak of sampling density, indicating a strong phenological match between flower visitors and Spipoll observers. Since sampling may be driven by either flower density or insect activity, we cannot conclude that foraging activity matches flowering phenology. Slight mismatches nevertheless appear for *Viburnum*, *Bellis* and *Taraxacum*, which are often sampled in winter, when visiting activity is lower.

**Figure A3.**
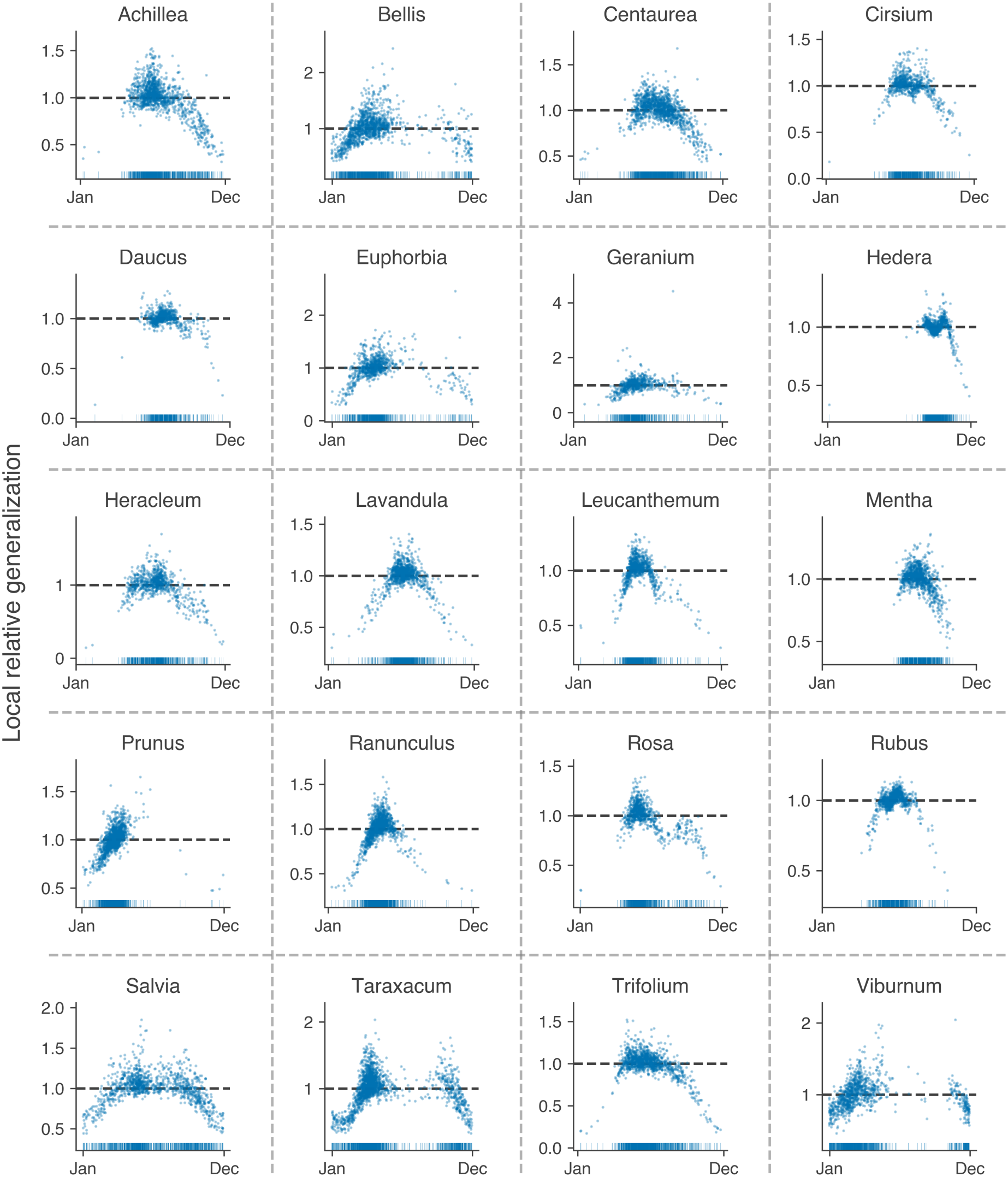
Marginal prediction ratios on the *day of the year* for each plant genus. Each data point is a Spipoll collection for which the interaction richness is predicted both with and without knowing the day of the sampling. Ratios between those predictions are ploted along the year for each of the 20 most sampled plant genera

## Appendix E

We characterise the shared information between each pair of groups by the proportion of the deviance explained by either of them. For two groups *A* and *B* and a plant genus *g* , it is define by Equation A2. The matrix display in Figure A4 contains values averaged over the 20 plant genera.

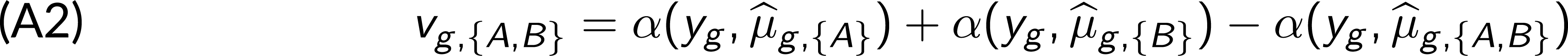

**Figure A4.**
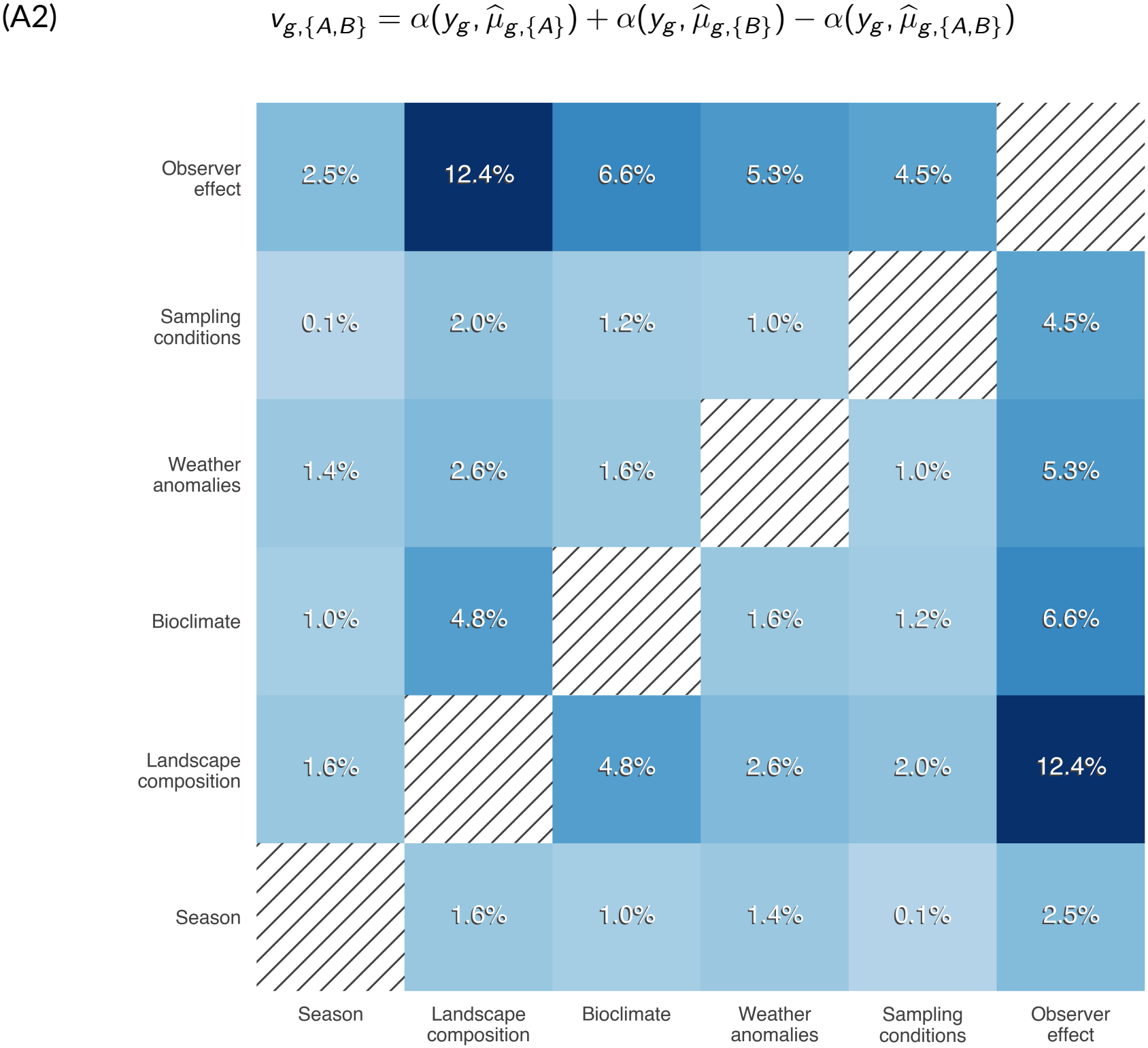
Pairwise shared information (deviance explained) between groups of variables, averaged over the 20 most sampled plant genera

## References

1. Abrahamczyk S, Kessler M, Roth T, Heer N (2022). Temporal Changes in the Swiss Flora: Implications for Flower-Visiting Insects. BMC Ecology and Evolution 22, 109. 10.1186/s12862-022-02061-2.

2. Akaike H (1973). Information Theory and an Extension of the Maximum Likelihood Principle. In: Second International Symposium on Information Theory. Ed. by B.N. Petrov. Budapest: Akademiai Kiadó, pp. 267–281.

3. Anakok E, Barbillon P, Fontaine C, Thebault E (2025). Bipartite Graph Variational Auto-Encoder with Fair Latent Representation to Account for Sampling Bias in Ecological Networks. 10.48550/arXiv.2403.02011. arXiv: 2403.02011 [stat.ML].

4. Baldock KCR, Memmott J, Ruiz-Guajardo JC, Roze D, Stone GN (2011). Daily Temporal Structure in African Savanna Flower Visitation Networks and Consequences for Network Sampling. Ecology 92, 687–698. 10.1890/10-1110.1.

5. Barbet-Massin M, Rome Q, Muller F, Perrard A, Villemant C, Jiguet F (2013). Climate Change Increases the Risk of Invasion by the Yellow-Legged Hornet. Biological Conservation 157, 4–10. 10.1016/j.biocon.2012.09.015.

6. Bascompte J, Jordano P, Melián CJ, Olesen JM (2003). The Nested Assembly of Plant–Animal Mutualistic Networks. Proceedings of the National Academy of Sciences 100, 9383–9387. 10.1073/pnas.1633576100.

7. Bergholz K, Sittel LP, Ristow M, Jeltsch F, Weiss L (2022). Pollinator Guilds Respond Contrastingly at Different Scales to Landscape Parameters of Land-use Intensity. Ecology and Evolution 12, e8708. 10.1002/ece3.8708.

8. Biesmeijer JC, Roberts SPM, Reemer M, Ohlemüller R, Edwards M, Peeters T, Schaffers AP, Potts SG, Kleukers R, Thomas CD, Settele J, Kunin WE (2006). Parallel Declines in Pollinators and Insect-Pollinated Plants in Britain and the Netherlands. Science 313, 351–354. 10.1126/science.1127863.

9. Bird TJ, Bates AE, Lefcheck JS, Hill NA, Thomson RJ, Edgar GJ, Stuart-Smith RD, Wotherspoon S, Krkosek M, Stuart-Smith JF, Pecl GT, Barrett N, Frusher S (2014). Statistical Solutions for Error and Bias in Global Citizen Science Datasets. Biological Conservation 173, 144–154. 10.1016/j.biocon.2013.07.037.

10. Borcard D, Legendre P, Drapeau P (1992). Partialling out the Spatial Component of Ecological Variation. Ecology 73, 1045–1055. 10.2307/1940179.

11. Brittain C, Vighi M, Bommarco R, Settele J, Potts S (2010). Impacts of a Pesticide on Pollinator Species Richness at Different Spatial Scales. Basic and Applied Ecology 11, 106–115. 10.1016/j.baae.2009.11.007.

12. Budescu DV (1993). Dominance Analysis: A New Approach to the Problem of Relative Importance of Predictors in Multiple Regression. Psychological Bulletin 114, 542–551. 10.1037/0033-2909.114.3.542.

13. CaraDonna PJ, Iler AM, Inouye DW (2014). Shifts in Flowering Phenology Reshape a Subalpine Plant Community. Proceedings of the National Academy of Sciences 111, 4916–4921. 10.1073/pnas.1323073111.

14. Cirtwill AR, Dalla Riva GV, Baker NJ, Ohlsson M, Norström I, Wohlfarth IM, Thia JA, Stouffer DB (2020). Related Plants Tend to Share Pollinators and Herbivores, but Strength of Phylogenetic Signal Varies among Plant Families. New Phytologist 226, 909–920. 10.1111/nph.16420.

15. Cohen J (2026). eobs.climate.and.weather.extraction. URL: https://github.com/jean-cohen/eobs.climate.and.weather.extraction.

16. Cohen J, Guerber J (2025). corine.land.cover.landuse.extraction. URL: https://github.com/jean-cohen/corine.land.cover.landuse.extraction.

17. Cornes RC, Van Der Schrier G, Van Den Besselaar EJM, Jones PD (2018). An Ensemble Version of the E-OBS Temperature and Precipitation Data Sets. Journal of Geophysical Research: Atmospheres 123, 9391–9409. 10.1029/2017JD028200.

18. Cranmer L, McCollin D, Ollerton J (2012). Landscape Structure Influences Pollinator Movements and Directly Affects Plant Reproductive Success. Oikos 121, 562–568. 10.1111/j.1600-0706.2011.19704.x.

19. Deguines N, De Flores M, Loïs G, Julliard R, Fontaine C (2018). Fostering Close Encounters of the Entomological Kind. Frontiers in Ecology and the Environment 16, 202–203. 10.1002/fee.1795.

20. Deguines N, Julliard R, De Flores M, Fontaine C (2012). The Whereabouts of Flower Visitors: Contrasting Land-Use Preferences Revealed by a Country-Wide Survey Based on Citizen Science. PLoS ONE 7. Ed. by Jeff Ollerton, e45822. 10.1371/journal.pone.0045822.

21. Desaegher J, Chiron F, Bessa-Gomes C (2023). Nationwide Study of the Triple Landscape Gradient across Natural, Agricultural and Urban Areas for the Richness of Flower-Visiting Insects. Biological Conservation 288, 110355. 10.1016/j.biocon.2023.110355.

22. Desaegher J, Nadot S, Fontaine C, Colas B (2018). Floral Morphology as the Main Driver of Flower-Feeding Insect Occurrences in the Paris Region. Urban Ecosystems 21, 585–598. 10.1007/s11252-018-0759-5.

23. Dicks LV, Breeze TD, Ngo HT, Senapathi D, An J, Aizen MA, Basu P, Buchori D, Galetto L, Garibaldi LA, Gemmill-Herren B, Howlett BG, Imperatriz-Fonseca VL, Johnson SD, Kovács-Hostyánszki A, Kwon YJ, Lattorff HMG, Lungharwo T, Seymour CL, Vanbergen AJ, et al. (2021). A Global-Scale Expert Assessment of Drivers and Risks Associated with Pollinator Decline. Nature Ecology & Evolution 5, 1453–1461. 10.1038/s41559-021-01534-9.

24. Dirzo R, Young HS, Galetti M, Ceballos G, Isaac NJB, Collen B (2014). Defaunation in the Anthropocene. Science 345, 401–406. 10.1126/science.1251817.

25. Duchenne F, Thébault E, Michez D, Elias M, Drake M, Persson M, Rousseau-Piot JS, Pollet M, Vanormelingen P, Fontaine C (2019). Phenological Shifts Alter the Seasonal Structure of Pollinator Assemblages in Europe. Nature Ecology & Evolution 4, 115–121. 10.1038/s41559-019-1062-4.

26. Duchenne F, Fontaine C (2024). Weather Explains Inter-annual Variability, but Not the Temporal Decline, in Insect Biomass. Insect Conservation and Diversity, icad.12769. 10.1111/icad.12769.

27. Efroymson MA (1960). Multiple Regression Analysis. Mathematical methods for digital computers, 191–203.

28. Egozcue JJ, Pawlowsky-Glahn V, Mateu-Figueras G, Barceló-Vidal C (2003). Isometric Logratio Transformations for Compositional Data Analysis. Mathematical Geology 35, 279–300. 10.1023/A:1023818214614.

29. Eichenberg D, Bowler DE, Bonn A, Bruelheide H, Grescho V, Harter D, Jandt U, May R, Winter M, Jansen F (2021). Widespread Decline in Central European Plant Diversity across Six Decades. Global Change Biology 27, 1097–1110. 10.1111/gcb.15447.

30. Eklöf A, Jacob U, Kopp J, Bosch J, Castro-Urgal R, Chacoff NP, Dalsgaard B, De Sassi C, Galetti M, Guimarães PR, Lomáscolo SB, Martín González AM, Pizo MA, Rader R, Rodrigo A, Tylianakis JM, Vázquez DP, Allesina S (2013). The Dimensionality of Ecological Networks. Ecology Letters 16. Ed. by Jennifer Dunne, 577–583. 10.1111/ele.12081.

31. European Commission. Directorate-General for Environment, Michez D, Boustani M, Sentil A, Benrezkallah J, de Manincor N, Wood TJ, Álvarez Fidalgo P, Aubert M, Bellotto V, Biella P, Bogusch P, Bosch J, Brau T, Browne K, Carion F, Castro L, Cederberg B, Clay J, Debont T, et al. (2026). European Red List of Bees. LU: Publications Office of the European Union. 10.2779/521877.

32. Fajgenblat M, Wijns R, De Knijf G, Stoks R, Lemmens P, Herremans M, Vanormelingen P, Neyens T, De Meester L (2025). Leveraging Massive Opportunistically Collected Datasets to Study Species Communities in Space and Time. Ecology Letters 28, e70094. 10.1111/ele.70094.

33. Fenster CB, Armbruster WS, Wilson P, Dudash MR, Thomson JD (2004). Pollination Syndromes and Floral Specialization. Annual Review of Ecology, Evolution, and Systematics 35, 375–403. 10.1146/annurev.ecolsys.34.011802.132347.

34. Fox R, Dennis E, Purdy K, Middlebrook I, Roy D, Noble D, Botham M, Bourn N (2023). The State of the UK’s Butterflies 2022.

35. Friedman M (1937). The Use of Ranks to Avoid the Assumption of Normality Implicit in the Analysis of Variance. Journal of the American Statistical Association 32, 675–701. 10.2307/2279372.

36. Ganuza C, Redlich S, Uhler J, Tobisch C, Rojas-Botero S, Peters MK, Zhang J, Benjamin CS, Englmeier J, Ewald J, Fricke U, Haensel M, Kollmann J, Riebl R, Uphus L, Müller J, Steffan-Dewenter I (2022). Interactive Effects of Climate and Land Use on Pollinator Diversity Differ among Taxa and Scales. Science Advances 8, eabm9359. 10.1126/sciadv.abm9359.

37. Geslin B, Le Féon V, Folschweiller M, Flacher F, Carmignac D, Motard E, Perret S, Dajoz I (2016). The Proportion of Impervious Surfaces at the Landscape Scale Structures Wild Bee Assemblages in a Densely Populated Region. Ecology and Evolution 6, 6599–6615. 10.1002/ece3.2374.

38. Hallmann CA, Jongejans E, Hörren T, Sorg M, Siepel H, Mühlethaler R, Lehmann GUC, De Kroon H (2025). Weather Anomalies Cannot Explain Insect Decline. Nature 639, E7–E11. 10.1038/s41586-024-08528-0.

39. Hallmann CA, Sorg M, Jongejans E, Siepel H, Hofland N, Schwan H, Stenmans W, Müller A, Sumser H, Hörren T, Goulson D, De Kroon H (2017). More than 75 Percent Decline over 27 Years in Total Flying Insect Biomass in Protected Areas. PLOS ONE 12. Ed. by Eric Gordon Lamb, e0185809. 10.1371/journal.pone.0185809.

40. Halsch CA, Elphick CS, Bahlai CA, Forister ML, Wagner DL, Ware JL, Grames EM (2025). Meta-Synthesis Reveals Interconnections among Apparent Drivers of Insect Biodiversity Loss. BioScience. 10.1093/biosci/biaf034.

41. Hastie T, Tibshirani R (1986). Generalized Additive Models. Statistical Science 1. 10.1214/ss/1177013604.

42. Hegland SJ, Nielsen A, Lázaro A, Bjerknes AL, Totland Ø (2009). How Does Climate Warming Affect Plant-pollinator Interactions? Ecology Letters 12, 184–195. 10.1111/j.1461-0248.2008.01269.x.

43. Hervías-Parejo S, Colom P, Beltran Mas R, E. Serra P, Pons S, Mesquida V, Traveset A (2023). Spatio-temporal Variation in Plant–Pollinator Interactions: A Multilayer Network Approach. Oikos 2023, e09818. 10.1111/oik.09818.

44. Hijmans RJ, Brown A, Barbosa M (2020). Terra: Spatial Data Analysis. 10.32614/CRAN.package.terra.

45. Hijmans RJ, Phillips S, Leathwick J, Elith J (2010). Dismo: Species Distribution Modeling. 10.32614/CRAN.package.dismo.

46. Hirayama GS, Tomita M, Ushimaru A (2025). Impacts of Agricultural Intensification and Abandonment on Plant and Pollinator Diversity, Their Mutualistic Networks, and Pollination Services. Agriculture, Ecosystems & Environment 381, 109437. 10.1016/j.agee.2024.109437.

47. Johnston A, Fink D, Hochachka WM, Kelling S (2018). Estimates of Observer Expertise Improve Species Distributions from Citizen Science Data. Methods in Ecology and Evolution 9. Ed. by Nick Isaac, 88–97. 10.1111/2041-210X.12838.

48. Kennedy CM, Lonsdorf E, Neel MC, Williams NM, Ricketts TH, Winfree R, Bommarco R, Brittain C, Burley AL, Cariveau D, Carvalheiro LG, Chacoff NP, Cunningham SA, Danforth BN, Dudenhöffer JH, Elle E, Gaines HR, Garibaldi LA, Gratton C, Holzschuh A, et al. (2013). A Global Quantitative Synthesis of Local and Landscape Effects on Wild Bee Pollinators in Agroecosystems. Ecology Letters 16. Ed. by Marti Anderson, 584–599. 10.1111/ele.12082.

49. Knop E, Zoller L, Ryser R, Gerpe C, Hörler M, Fontaine C (2017). Artificial Light at Night as a New Threat to Pollination. Nature 548, 206–209. 10.1038/nature23288.

50. Knudsen JT, Eriksson R, Gershenzon J, Ståhl B (2006). Diversity and Distribution of Floral Scent. The Botanical Review 72, 1–120. 10.1663/0006-8101(2006)72[1:DADOFS]2.0.CO;2.

51. Kosztra B, Büttner G, Hazeu G, Arnold S (2017). Updated CLC Illustrated Nomenclature Guidelines. Updated CLC Illustrated Nomenclature Guidelines. European Environment Agency.

52. Kudo G, Cooper EJ (2019). When Spring Ephemerals Fail to Meet Pollinators: Mechanism of Phenological Mismatch and Its Impact on Plant Reproduction. *Proceedings*. Biological Sciences 286, 20190573. 10.1098/rspb.2019.0573.

53. Kudo G, Ida TY (2013). Early Onset of Spring Increases the Phenological Mismatch between Plants and Pollinators. Ecology 94, 2311–2320. 10.1890/12-2003.1.

54. Lai J, Tang J, Li T, Zhang A, Mao L (2024). Evaluating the Relative Importance of Predictors in Generalized Additive Models Using the Gam.Hp R Package. Plant Diversity 46, 542–546. 10.1016/j.pld.2024.06.002.

55. Lindeman RH, Merenda PF, Gold RZ (1980). Introduction to Bivariate and Multivariate Analysis. Glenview, Ill: Scott, Foresman.

56. Lister BC, Garcia A (2018). Climate-Driven Declines in Arthropod Abundance Restructure a Rainforest Food Web. Proceedings of the National Academy of Sciences of the United States of America 115, E10397–E10406. 10.1073/pnas.1722477115.

57. Lundberg S, Lee SI (2017). A Unified Approach to Interpreting Model Predictions. 10.48550/ARXIV.1705.07874.

58. McFadden D (1972). Conditional Logit Analysis of Qualitative Choice Behavior. *Working Paper Np. 199/BART 10*.

59. Medley KA (2010). Niche Shifts during the Global Invasion of the Asian Tiger Mosquito, *Aedes Albopictus* Skuse (Culicidae), Revealed by Reciprocal Distribution Models. Global Ecology and Biogeography 19, 122–133. 10.1111/j.1466-8238.2009.00497.x.

60. Memmott J, Waser NM, Price MV (2004). Tolerance of Pollination Networks to Species Extinctions. Proceedings of the Royal Society of London. Series B: Biological Sciences 271, 2605–2611. 10.1098/rspb.2004.2909.

61. Meyer B, Jauker F, Steffan-Dewenter I (2009). Contrasting Resource-Dependent Responses of Hoverfly Richness and Density to Landscape Structure. Basic and Applied Ecology 10, 178–186. 10.1016/j.baae.2008.01.001.

62. Michez D, Rasmont P, Benrezkallah J, Reverté S, De Manincor N, Sentil A, Ghisbain G (2025). Biogeography of European Bees. In: Hidden and Wild: An Integrated Study of European Wild Bees. Ed. by Giovanni Cilia, Rosa Ranalli, Laura Zavatta, and Simone Flaminio. Cham: Springer Nature Switzerland, pp. 119–135. 10.1007/978-3-031-76742-5_4.

63. Müller J, Hothorn T, Yuan Y, Seibold S, Mitesser O, Rothacher J, Freund J, Wild C, Wolz M, Menzel A (2024). Weather Explains the Decline and Rise of Insect Biomass over 34 Years. Nature 628, 349–354. 10.1038/s41586-023-06402-z.

64. Nemenyi PB (1963). Distribution-Free Multiple Comparisons. Princeton University.

65. Olesen JM, Dupont YL, Ehlers BK, Hansen DM (2007). The Openness of a Flower and Its Number of Flower-visitor Species. TAXON 56, 729–736. 10.2307/25065856.

66. Ollerton J (2017). Pollinator Diversity: Distribution, Ecological Function, and Conservation. Annual Review of Ecology, Evolution, and Systematics 48, 353–376. 10.1146/annurev-ecolsys-110316-022919.

67. Ollerton J, Alarcón R, Waser NM, Price MV, Watts S, Cranmer L, Hingston A, Peter CI, Rotenberry J (2009). A Global Test of the Pollination Syndrome Hypothesis. Annals of Botany 103, 1471–1480. 10.1093/aob/mcp031.

68. Ollerton J, Erenler H, Edwards M, Crockett R (2014). Extinctions of Aculeate Pollinators in Britain and the Role of Large-Scale Agricultural Changes. Science 346, 1360–1362. 10.1126/science.1257259.

69. Ollerton J, Killick A, Lamborn E, Watts S, Whiston M (2007). Multiple Meanings and Modes: On the Many Ways to Be a Generalist Flower. TAXON 56, 717–728. 10.2307/25065855.

70. Ollerton J, Winfree R, Tarrant S (2011). How Many Flowering Plants Are Pollinated by Animals? Oikos 120, 321–326. 10.1111/j.1600-0706.2010.18644.x.

71. Owen G (1977). Values of Games with a Priori Unions. In: Mathematical Economics and Game Theory. Ed. by M. Beckmann, H. P. Künzi, Rudolf Henn, and Otto Moeschlin. Vol. 141. Berlin, Heidelberg: Springer Berlin Heidelberg, pp. 76–88. 10.1007/978-3-642-45494-3_7.

72. Pohlert T (2018). PMCMRplus: Calculate Pairwise Multiple Comparisons of Mean Rank Sums Extended. 10.32614/CRAN.package.PMCMRplus.

73. Porcher E, Fontaine C (2019). Paysages, Pollinisateurs et Niveaux de Pollinisation. In: Paysage, Biodiversité Fonctionnelle et Santé Des Plantes.

74. Potts SG, Biesmeijer JC, Kremen C, Neumann P, Schweiger O, Kunin WE (2010). Global Pollinator Declines: Trends, Impacts and Drivers. Trends in Ecology & Evolution 25, 345–353. 10.1016/j.tree.2010.01.007.

75. Powney GD, Carvell C, Edwards M, Morris RKA, Roy HE, Woodcock BA, Isaac NJB (2019). Wide-spread Losses of Pollinating Insects in Britain. Nature Communications 10, 1018. 10.1038/s41467-019-08974-9.

76. Rose JP, Sytsma KJ (2021). Complex Interactions Underlie the Correlated Evolution of Floral Traits and Their Association with Pollinators in a Clade with Diverse Pollination Systems. Evolution 75, 1431–1449. 10.1111/evo.14220.

77. Sahli HF, Conner JK (2006). Characterizing Ecological Generalization in Plant-Pollination Systems. Oecologia 148, 365–372. 10.1007/s00442-006-0396-1.

78. Sánchez-Bayo F, Wyckhuys KA (2019). Worldwide Decline of the Entomofauna: A Review of Its Drivers. Biological Conservation 232, 8–27. 10.1016/j.biocon.2019.01.020.

79. Shapley LS (1951). Notes on the N-Person Game – II: The Value of an n-Person Game. *Santa Monica*, Calif.: RAND Corporation.

80. Soroye P, Newbold T, Kerr J (2020). Climate Change Contributes to Widespread Declines among Bumble Bees across Continents. Science 367, 685–688. 10.1126/science.aax8591.

81. Steffan-Dewenter I, Münzenberg U, Bürger C, Thies C, Tscharntke T (2002). SCALE-DEPENDENT EFFECTS OF LANDSCAPE CONTEXT ON THREE POLLINATOR GUILDS. Ecology 83, 1421–1432. 10.1890/0012-9658(2002)083[1421:SDEOLC]2.0.CO;2.

82. Štrumbelj E, Kononenko I (2010). An Efficient Explanation of Individual Classifications Using Game Theory. Journal of Machine Learning Research 11, 1–18.

83. Vicens N, Bosch J (2000). Weather-Dependent Pollinator Activity in an Apple Orchard, with Special Reference to *Osmia Cornuta* and *Apis Mellifera* (Hymenoptera: Megachilidae and Apidae). Environmental Entomology 29, 413–420. 10.1603/0046-225X-29.3.413.

84. Villemant C, Barbet-Massin M, Perrard A, Muller F, Gargominy O, Jiguet F, Rome Q (2011). Predicting the Invasion Risk by the Alien Bee-Hawking Yellow-Legged Hornet Vespa Velutina Nigrithorax across Europe and Other Continents with Niche Models. Biological Conservation 144, 2142–2150. 10.1016/j.biocon.2011.04.009.

85. Walker K, Humphrey TA, Stroh P, Pescott O (2025). *England’s Changing Flora: A Summary of the Results of Plant Atlas* 2020. Tech. rep. Zenodo. 10.5281/ZENODO.17201328.

86. Waser NM, Chittka L, Price MV, Williams NM, Ollerton J (1996). Generalization in Pollination Systems, and Why It Matters. Ecology 77, 1043–1060. 10.2307/2265575.

87. Weiner CN, Werner M, Linsenmair KE, Blüthgen N (2014). Land-use Impacts on Plant–Pollinator Networks: Interaction Strength and Specialization Predict Pollinator Declines. Ecology 95, 466–474. 10.1890/13-0436.1.

88. Williams BK, Brown ED (2019). Sampling and Analysis Frameworks for Inference in Ecology. Methods in Ecology and Evolution 10. Ed. by Rachel McCrea, 1832–1842. 10.1111/2041-210X.13279.

89. Winfree R, Aguilar R, Vázquez DP, LeBuhn G, Aizen MA (2009). A Meta-analysis of Bees’ Responses to Anthropogenic Disturbance. Ecology 90, 2068–2076. 10.1890/08-1245.1.

90. Wood S (2000). Mgcv: Mixed GAM Computation Vehicle with Automatic Smoothness Estimation. 10.32614/CRAN.package.mgcv.

91. Xiao Y, Li X, Cao Y, Hu W (2017). A Global Change of Specialization and Generalization in Pollination Networks from the Plant Perspective. Russian Journal of Ecology 48, 143–151. 10.1134/S1067413617220027.

92. Zych M (2007). On Flower Visitors and True Pollinators: The Case of Protandrous Heracleum Sphondylium L. (Apiaceae). Plant Systematics and Evolution 263, 159–179. 10.1007/s00606-006-0493-y.

